# Designing broad and ultrapotent antiviral therapeutics *via* multivalency

**DOI:** 10.64898/2026.12.22.772676

**Authors:** Yuanchi Pang, Tong Wang, Siyun Liang, Nicholas A. Miller, Jung Ho Choi, Peter J. Halfmann, Duo Xu

## Abstract

Antigenic variation is a central challenge in therapeutic development against rapidly evolving pathogens, as exemplified during the COVID-19 pandemic when continuous viral evolution rendered therapeutic antibodies ineffective. Engineered receptor decoys, such as angiotensin-converting enzyme 2 (ACE2) for betacoronaviruses, are broadly effective against viral variants by recapitulating host-virus interactions, although their potency can be limited by insufficient binding affinity for viral spike proteins. Here we leverage avidity and design a series of multivalent ACE2 *via* genetic fusion with coiled-coil motifs and investigate how multivalency impacts binding affinity and viral neutralization. We show that viral neutralization improved progressively from monovalent to heptavalent ACE2 and reached picomolar potency, although apparent affinity plateaued beyond trimeric valency. Electron microscopy analysis reveals valency-dependent inter-spike crosslinking, in which high-valency ACE2 induced micron-sized aggregates of spike-ferritin nanoparticles, providing an additional mechanism for enhanced neutralization. Both prophylactic and therapeutic treatment with heptavalent ACE2 significantly reduced viral replication in K18-hACE2 mice challenged with the SARS-CoV-2 LP.8.1 variant or the bat sarbecovirus WIV1-CoV, and prophylactic treatment protected against lethal challenge with WIV1-CoV. In addition to ACE2, we demonstrate that multivalent dipeptidyl peptidase-4 (DPP4) broadly and potently neutralized different merbecoviruses, while increasing the valency of bebtelovimab restored neutralizing activity against its escape variant. Together, our results provide mechanistic insight into the multivalency effect and establish a generalizable approach for developing broad-spectrum and ultrapotent antiviral therapeutics against antigenically diverse and emerging viral threats.

## Introduction

Monoclonal antibody (mAb) therapies have demonstrated clinical success during the coronavirus disease 2019 (COVID-19) pandemic, caused by severe acute respiratory syndrome coronavirus 2 (SARS-CoV-2)^1–3^. Majority of these mAbs block viral entry by binding to the SARS-CoV-2 spike protein and disrupting the interaction between its receptor-binding domain (RBD) and the host receptor angiotensin-converting enzyme 2 (ACE2)^4,5^. Although many mAbs were rapidly developed, mutations in the RBD of SARS-CoV-2 Omicron variants of concern (VOCs) conferred resistance to their neutralizing activity^6–8^, resulting in revoked emergency use authorizations by the US Food and Drug Administration (FDA). Pemivibart was recently authorized for pre-exposure prophylaxis in immunocompromised patients^9^, but mutations in Omicron subvariants have emerged that reduce susceptibility to pemivibart^10^. Beyond SARS-CoV-2 variants, the absence of clinically available treatment for zoonotic, pandemic-potential CoVs highlights the urgent need for broadly effective therapeutics that can resist antigenic variation and viral evolution.

Engineered receptor decoys, such as ACE2 variants for CoVs, are a promising alternative to mAbs, as they offer unparalleled breadth across viral variants that share the same host receptor by reproducing host-virus interactions^11,12^. Current strategies to develop ACE2-based decoys have primarily focused on enhancing binding affinity for spike through protein engineering^13–16^ or increasing avidity *via* fusion with the fragment crystallizable (Fc) region of immunoglobulins (IgG or IgM)^16–21^. While engineered ACE2 was optimized for high-affinity binding to SARS-CoV-2 spike and RBD^13–16^, its cross-neutralizing activity against certain zoonotic CoVs (*e.g.*, Rs4231) was weaker than that of native ACE2^16^, potentially due to reduced binding to divergent spike proteins. Dimeric ACE2-IgG-Fc effectively neutralized existing SARS-CoV-2 VOCs^16–19^, yet its potency decreased against other CoVs (*e.g.*, SARS-CoV) when the corresponding RBD and spike proteins had reduced affinity for ACE2^4,19^. Tethering ACE2-IgG-Fc with a non-neutralizing antibody targeting the S2 subunit of SARS-CoV-2 spike enhanced its neutralizing activity^22,23^, whereas its potency decreased against zoonotic CoVs because the antibody has reduced affinity for divergent spike proteins, while dimeric ACE2 remains the neutralizing component^23^. Further increasing ACE2 valency with IgM-Fc improved its neutralization potency^20,21^, although the large size, structural heterogeneity, and extensive glycosylation of IgM-based molecules pose challenges for recombinant expression^24^. Beyond these distinct valencies provided by Fc fusion, the exact mechanism by which multivalency governs binding affinity and viral neutralization remains incompletely defined. Additionally, it remains unknown whether ACE2-based receptor decoys extend *in vitro* neutralization to *in vivo* protection against pre-emergent, pandemic-potential CoVs.

Here we design a series of multivalent ACE2 *via* genetic fusion with coiled-coil motifs, ranging from dimeric to heptameric structures, and systematically investigate how multivalency and its geometry impact binding affinity and viral neutralization (**Figure 1a**). We show that although apparent affinity no longer increased beyond trimeric valency, viral neutralization continued to improve from monovalent to heptavalent ACE2, with the latter achieving picomolar potency against almost all ACE2-tropic CoVs tested. Although binding affinity is considered the primary driver of neutralization potency, extensive inter-spike crosslinking by high-valency ACE2 provided an alternative mechanism to enhance neutralization. We further demonstrate the *in vivo* efficacy of heptavalent ACE2 against the SARS-CoV-2 LP.8.1 variant or the bat sarbecovirus WIV1-CoV in K18-hACE2 mice. Beyond ACE2, our multivalent approach enhanced the potency of dipeptidyl peptidase-4 (DPP4) against different merbecoviruses^25^ and restored the neutralizing activity of bebtelovimab^3^, a previously FDA-authorized mAb to treat SARS-CoV-2 infection, against its escape variant.

**Figure 1.**
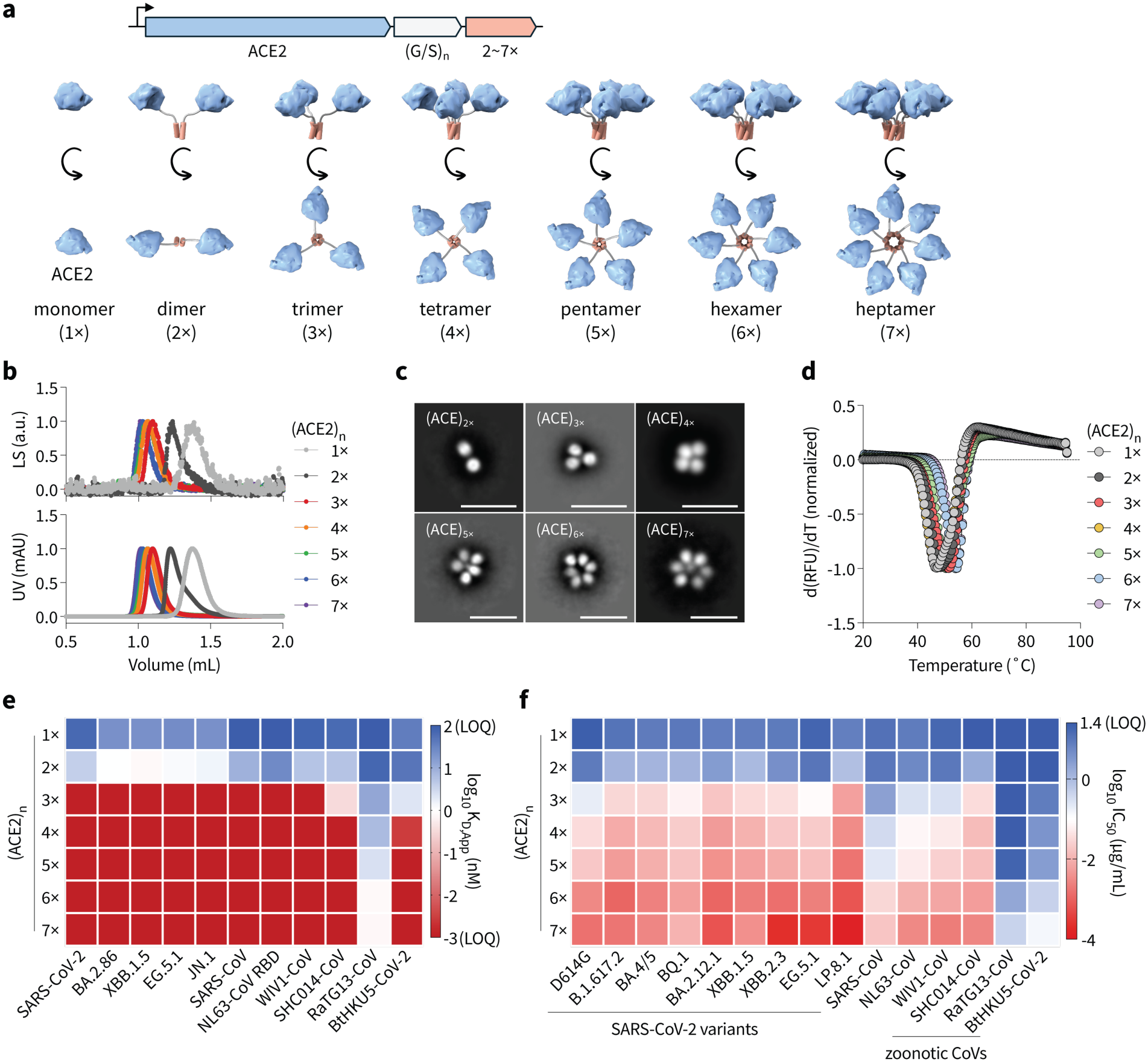
Design and characterization of multivalent ACE2 or (ACE2)_n_. **a**, Schematic illustration of (ACE2)_n_ design *via* genetic fusion with coiled-coil motifs, ranging from dimeric to heptameric structures. **b**, Size-exclusion chromatography coupled with multi-angle light scattering analysis of (ACE2)_n_. UV and LS represent absorbance at 280 nm and light scattering signals, respectively. **c**, Representative 2D class averages of (ACE2)_n_ generated from negative-stain electron microscopy (nsEM) imaging. **d**, Thermal melting profiles of (ACE2)_n_ measured by differential scanning fluorimetry. **e**, Heatmap of the apparent affinity (K_D,App_) of (ACE2)_n_ for RBDs from different ACE2-tropic CoVs. K_D,App_ was calculated based on individual binding curves in **Figure S2a-k** and presented as the geometric mean of log_10_-transformed values from three independent measurements. LOQ indicates the limit of quantification (100 nM and 10^-3^ nM). **f**, Heatmap of half-maximal inhibitory concentration (IC_50_) values of (ACE2)_n_ against different ACE2-tropic CoVs. IC_50_ was calculated based on individual neutralization curves in **Figure S3a-o** and presented as the geometric mean of log_10_-transformed values from three independent assays. LOQ indicates the limit of quantification (25 µg mL^-1^).

## Results

### Design and characterization of multivalent ACE2

To generate multivalent ACE2 or (ACE2)_n_ (*n*=1-7×), we genetically fused a series of coiled-coil motifs to the C-terminus of catalytically inactivated ACE2^14^ *via* a flexible glycine-serine (G/S) linker (**Figure 1a**). (ACE2)_n_ were expressed in Expi293F cells *via* transient transfection and purified to homogeneity (**Figure S1a,b**). (ACE2)_n_ appeared as monodisperse populations on size-exclusion chromatography coupled with multi-angle light scattering (**Figure 1b**), with gradually increased molecular weight (Mw) distributions (**Figure S1c**). Similarly, we observed distinct oligomeric structures of (ACE2)_n_ by negative-stain electron microscopy (nsEM, **Figure S1d**), which aligned with their designed valency (**Figure 1c**). Analysis of 2D class averages for high-valency (ACE2)_n_ (*n*=5-7×) also revealed oligomeric structures with fewer than expected ACE2 units (**Figure S1e**), presumably due to structural flexibility, where individual ACE2s within each multimer were not present on the same focal plane. Additionally, fusion with coiled-coil motifs preserved the thermal stability (**Figure 1d**) and melting temperature (T_m_) of ACE2 (**Figure S1f**).

We next used biolayer interferometry (BLI) to evaluate binding affinity of (ACE2)_n_ for RBD from diverse ACE2-tropic CoVs, including SARS-CoV-2 VOCs, SARS-CoV, NL63-CoV, and several zoonotic CoVs (**Figure S2a-k**). Compared to (ACE2)_1×_ with relatively low binding affinity for RBD, increased valency in (ACE2)_2-7×_ significantly enhanced their RBD binding through faster association rates and almost negligible dissociation (**Figure 1e**). Across all RBD binding, although ACE2 has the lowest intrinsic affinity for the RaTG13-CoV^26^ and BtHKU5-CoV-2 RBDs^27^, (ACE2)_6×_ and (ACE2)_7×_ increased apparent affinity by almost 10,000-fold toward the subnanomolar range (**Figure S2j,k**). Consistent with RBD binding, increased valency also improved (ACE2)_n_ binding to SARS-CoV-2 spike (**Figure S2l**). Additionally, enhanced binding by (ACE2)_n_ did not result from poly-reactivity, as (ACE2)_n_ did not bind RBD from a non-ACE2-tropic virus (Rf1-CoV)^28^, H1 influenza hemagglutinin, or Ebola glycoprotein (**Figure S2m-o**).

### Progressively enhanced viral neutralization of (ACE2)_n_ mediated by inter-spike crosslinking

We next examined whether enhanced binding translated to improved neutralizing activity using pseudoviral infection assays (**Figure S3a-o**). While (ACE2)_1×_ showed partial to no neutralization even at the highest concentration tested (25 µg mL^-1^), increased valency in (ACE2)_2-7×_ correlated with progressively enhanced neutralizing activity, with (ACE2)_6×_ and (ACE2)_7×_ achieving picomolar potency against most pseudoviruses tested, including SARS-CoV-2 VOCs, SARS-CoV, NL63-CoV, and several zoonotic CoVs (**Figure 1f**). Consistent with the binding results (**Figure S2j,k**), RaTG13-CoV and BtHKU5-CoV-2 pseudoviruses were the most difficult to neutralize until the valency exceeded five (**Figure S3n,o**), with (ACE2)_6×_ and (ACE2)_7×_ improving the half-maximal inhibitory concentration (IC_50_) to the nanomolar range. Enhanced pseudoviral neutralization was validated with authentic SARS-CoV-2 (D614G variant) and WIV1-CoV, and a similar trend was observed in the focus reduction neutralization test (FRNT, **Figure S3p,q**). Moreover, addition of (ACE2)_n_ did not affect cell viability at the highest concentration (25 µg mL^-1^) used in the neutralization assays (**Figure S3r**).

In addition to neutralization assays, we employed the split nano-luciferase system^29^ (LgBiT and HiBiT) to evaluate the impact of (ACE2)_n_ on virus-host fusion kinetics. Given that complementation of the two BiT subunits reconstitutes the functional nano-luciferase, we transiently transfected Expi293F cells to express full-length ACE2 fused with a C-terminal LgBiT subunit, while generating SARS-CoV-2 (D614G variant) pseudoviruses with a HiBiT subunit fused to the C-terminus of spike (**Figure S4a**). At high concentrations (25, 2.5, or 0.25 µg mL^-1^), high-valency (ACE2)_n_ (*n*=4-7×) effectively blocked viral fusion with ACE2-expressing cells, compared with (ACE2)_1-3×_ (**Figure S4b-d**). Even at 0.025 µg mL^-1^, (ACE2)_6×_ and (ACE2)_7×_ reduced virus-host fusion by approximately 50% relative to the control (**Figure S4e**), although fusion inhibition was no longer detectable at (ACE2)_n_ concentrations below 0.025 µg mL^-1^ (**Figure S4f,g**). Together, inhibition of viral fusion by (ACE2)_n_ correlated with viral neutralization profiles.

Because neutralization potency continued to improve beyond improvement from apparent affinity, we hypothesized that crosslinking of spike proteins provided an alternative mechanism for the valency-dependent enhancement^30^. To test this, we used spike-ferritin nanoparticles^31^ as a surrogate for SARS-CoV-2 virions (**Figure 2a**) and incubated them with (ACE2)_n_ before examining complex formation *via* nsEM (**Figure S5a**). Whereas incubation with (ACE2)_1×_ or (ACE2)_2×_ did not trigger any crosslinking (**Figure 2b,c, Figure S5b,c**), (ACE2)_3×_ and (ACE2)_4×_ crosslinked multiple spike-ferritin nanoparticles, resulting in visible aggregates of several hundred nanometers in diameter (**Figure 2d,e, Figure S5d,e**). By contrast, (ACE2)_5-7×_ substantially enhanced inter-spike crosslinking and induced micron-sized aggregates of spike-ferritin nanoparticles (**Figure 2f-h**). Compared with (ACE2)_5×_, incubating spike-ferritin nanoparticles with (ACE2)_6×_ or (ACE2)_7×_ for 5 min was sufficient to form extensive aggregates (**Figure S5f-h**). This enhanced crosslinking may reduce accessibility of functional spike proteins to ACE2 receptors on host cells, thereby serving as an additional mechanism to boost neutralization potency beyond apparent affinity.

**Figure 2.**
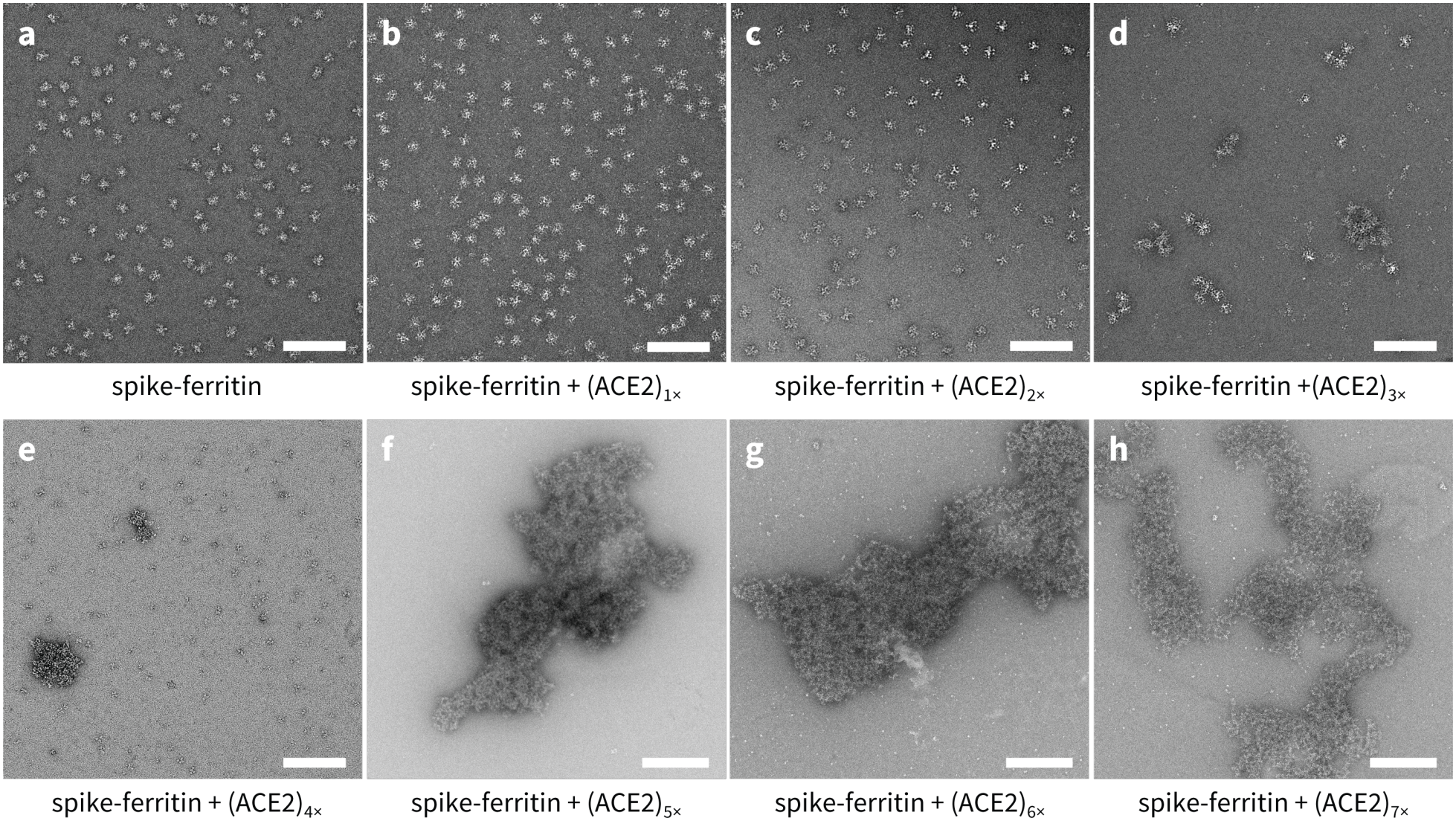
nsEM analysis of inter-spike crosslinking by (ACE2)_n_. Representative nsEM images of complex formation between (ACE2)_n_ and spike-ferritin nanoparticles after 30 min incubation. Spike-ferritin nanoparticles alone served as the control (**a**). Scale bar, 200 nm in **a-e** and 500 nm in **f-h**.

### Geometry of (ACE2)_n_ impacts apparent affinity and viral neutralization

Besides unidirectional display of ACE2, we next investigated the impact of geometry on binding and neutralization using antiparallel coiled-coil motifs (**Figure 3a**). Antiparallel (ACE2)_2×_ and (ACE2)_4×_ were recombinantly expressed and purified (**Figure S6a,b**) with distinct multimeric structures under nsEM (**Figure 3b**) and similar thermal stability to (ACE2)_2×_ and (ACE2)_4×_ (**Figure S6c,d**). While RBD binding by (ACE2)_2×_ and antiparallel (ACE2)_2×_ was comparable, (ACE2)_4×_ exhibited stronger binding than antiparallel (ACE2)_4×_, with negligible dissociation (**Figure 3c**). Despite similar apparent affinity (**Figure 3d**), antiparallel (ACE2)_2×_ was more potently neutralizing than (ACE2)_2×_ (**Figure 3e,f**), as the antiparallel structure crosslinked spike-ferritin nanoparticles more effectively (**Figure S6e**). Conversely, the weaker RBD binding and less efficient inter-spike crosslinking by antiparallel (ACE2)_4×_ resulted in an approximately tenfold higher IC_50_ than that of (ACE2)_4×_ (**Figure 3e,f, Figure S6f**), suggesting that the geometry and effective local concentration were critical for enhancing apparent affinity and inter-spike crosslinking.

**Figure 3.**
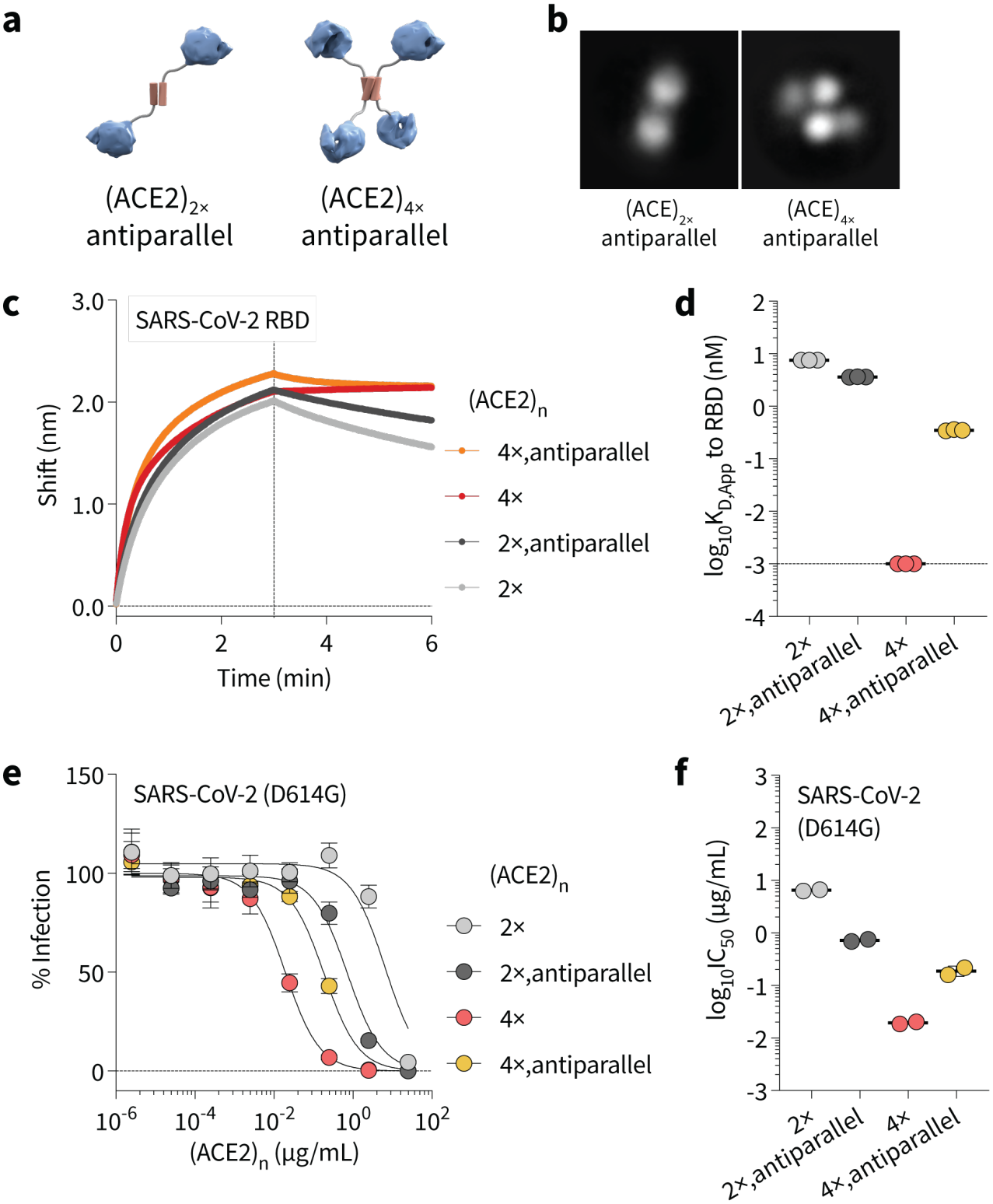
Geometry impacts apparent affinity and viral neutralization. **a**, Schematic illustration of antiparallel (ACE2)_2×_ or (ACE2)_4×_. **b**, Representative 2D class averages of antiparallel (ACE2)_2×_ or (ACE2)_4×_ generated from nsEM imaging. **c**, BLI binding and **d**, K_D,App_ of (ACE2)_n_ for SARS-CoV-2 RBD. K_D,App_ was calculated based on binding curves in (**c**) and presented as the geometric mean of log_10_-transformed values from three independent measurements. The vertical dashed line indicates the beginning of dissociation (**c**), and the horizontal dashed line indicates the limit of quantification (10^-3^ nM in **d**). **e**, Neutralization and **f**, IC_50_ against SARS-CoV-2 (D614G variant) pseudovirus by (ACE2)_n_. IC_50_ was calculated based on neutralization curves in (**e**) and presented as the geometric mean of log_10_-transformed values from two independent measurements (**f**).

### Treatment with (ACE2)_7×_ reduces viral replication and protects against lethal challenge

Based on the *in vitro* results, we evaluated the protective efficacy of (ACE2)_n_ against viral challenge *in vivo*. We first assessed the pharmacokinetics and immunogenicity of (ACE2)_6×_ and (ACE2)_7×_ following intraperitoneal injection in C57BL/6 mice (**Figure S7a**). Unlike IgGs with Fc domains that extend their circulation half-life^32^, both (ACE2)_6×_ and (ACE2)_7×_ had short serum half-lives (3.4 and 4.8 hours, respectively) (**Figure S7b**), similar to previous studies on ACE2-based therapeutics^23^. Administration of (ACE2)_6×_ and (ACE2)_7×_ did not induce anti-ACE2 antibody responses when we measured serum reactivity three weeks post-injection (**Figure S7c**). Given the short half-lives of (ACE2)_6×_ and (ACE2)_7×_ and the primary site of viral infection, we envision that intranasal administration (*e.g.*, nasal spray or drops) is a suitable route to maintain the effective local concentration within the respiratory tract. We therefore selected the most potent (ACE2)_7×_ and administered it *via* the intranasal route 24 hours before (the prophylactic arm) or after (the therapeutic arm) viral inoculation in K18-hACE2 mice^33^. Three days post-infection, lung and nasal turbinate tissues were harvested to quantify viral replication. When challenged with the SARS-CoV-2 LP.8.1 variant (**Figure 4a**), prophylactic treatment substantially reduced viral loads in both lung (approximately 15,000-fold decrease) and nasal turbinate (approximately 10-fold decrease) relative to those in PBS-treated mice (**Figure 4b**). Therapeutic treatment also reduced viral loads by more than 200-fold in the lung and 6-fold in the nasal turbinate (**Figure 4c**). In addition to LP.8.1, we evaluated (ACE2)_7×_ against viral challenge with WIV1-CoV, a pre-emergent, pandemic-potential sarbecovirus^34^ (**Figure 4d**). Both prophylactic and therapeutic treatment with (ACE2)_7×_ decreased viral loads in the lung by approximately 7,000- and 100-fold, respectively, three days post-infection (**Figure 4e,f**). (ACE2)_7×_ also reduced viral loads by more than 15- or 2-fold in the nasal turbinate prophylactically or therapeutically, relative to the PBS control. The greater reduction of SARS-CoV-2 LP.8.1 titers relative to WIV1-CoV titers correlated with the pseudoviral neutralization potency of (ACE2)_7×_ (**Figure S3i,l**). In a parallel study, prophylactic treatment with (ACE2)_7×_ protected 5/6 mice against lethal challenge with WIV1-CoV, while PBS-treated mice displayed rapid weight loss and all succumbed to infection (**Figure 4g-i**). These results extend *in vitro* neutralization to *in vivo* protection and demonstrate the efficacy of (ACE2)_7×_ against both existing SARS-CoV-2 variants and zoonotic, pandemic-potential CoVs.

**Figure 4.**
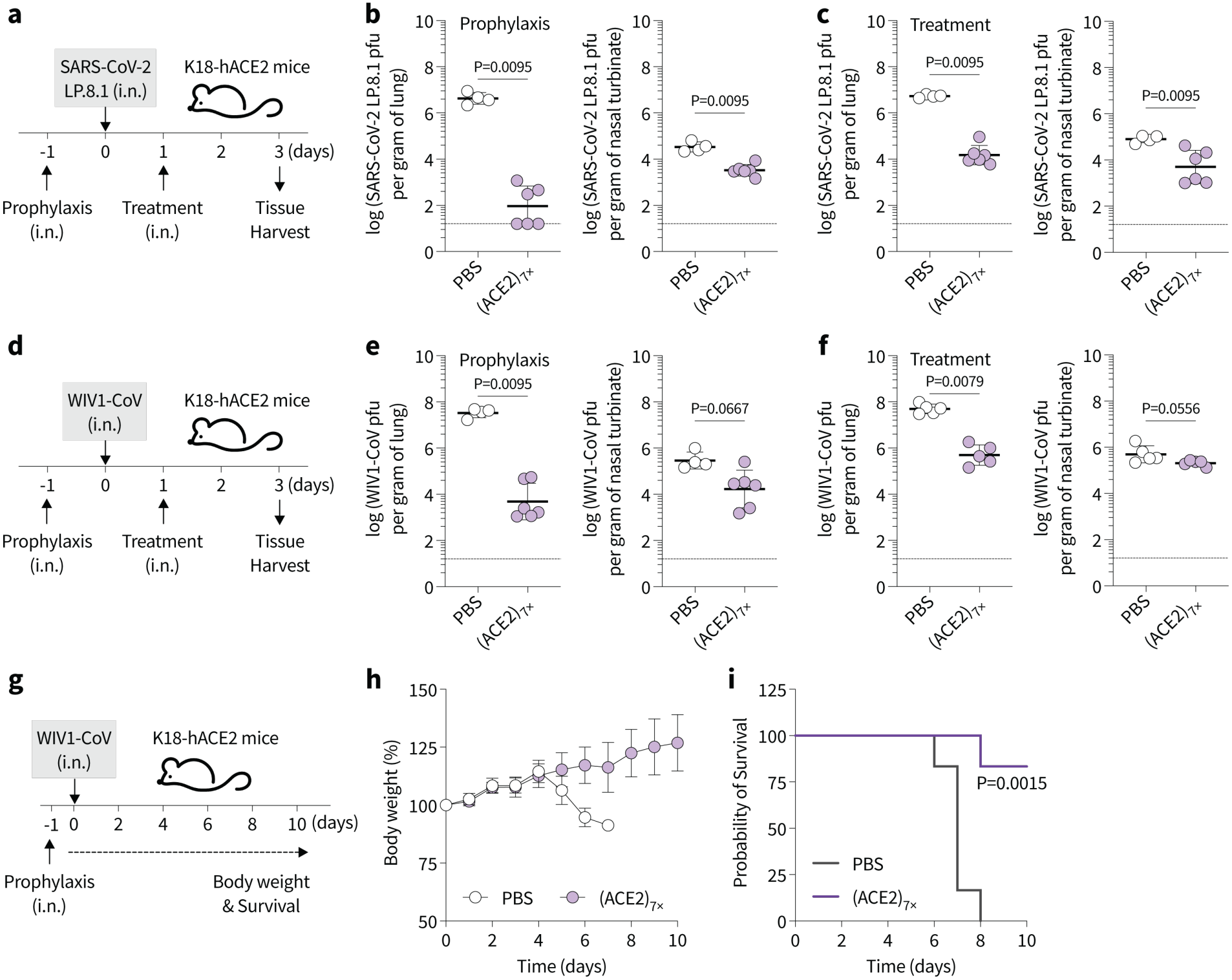
Protective efficacy of (ACE2)_7×_ against SARS-CoV-2 LP.8.1 and WIV1-CoV in K18-hACE2 mice. **a**, Intranasal administration of (ACE2)_7×_ 24 hours before (the prophylactic arm or prophylaxis) or after (the therapeutic arm or treatment) inoculation with SARS-CoV-2 LP.8.1 (10^5^ plaque-forming units or pfu). Lung and nasal turbinate tissues were harvested 3 days post-infection. **b,c**, SARS-CoV-2 LP.8.1 titers in the lung and nasal turbinate tissues following (**b**) prophylactic or (**c**) therapeutic treatment. **d**, Intranasal administration of (ACE2)_7×_ 24 hours before (the prophylactic arm) or after (the therapeutic arm) inoculation with WIV1-CoV (10^5^ pfu). Lung and nasal turbinate tissues were harvested 3 days post-infection. **e,f**, WIV1-CoV titers in the lung and nasal turbinate tissues following (**e**) prophylactic or (**f**) therapeutic treatment. Each circle represents a single mouse (*n*=4-6 per group), and mice treated with PBS served as the control. Viral titers are presented as geometric mean ± s.d. of the log_10_-transformed pfu, and dashed lines indicate the limit of detection (1.2 log_10_ pfu per gram tissue). Comparison of two groups was performed using the two-tailed Mann–Whitney U-test (**b,c,e,f**). **g**, Mice were treated with (ACE2)_7×_ *via* the intranasal route 24 hours before inoculation with WIV1-CoV (10^5^ pfu) to assess protective efficacy of (ACE2)_7×_. **h**, Body weight loss and **I**, Kaplan-Meier survival curves of K18-hACE2 mice after lethal challenge with WIV1-CoV. Data are presented as mean ± s.d. (**g**), and comparison of survival curves was performed using a pairwise log-rank test (**h**). *P* values of 0.05 or less were considered significant.

### Generalizability of the multivalent design to non-ACE2-tropic viruses

Besides ACE2-tropic CoVs, merbecoviruses, including Middle East respiratory syndrome coronavirus (MERS-CoV), are considered pandemic-potential pathogens^35^, and many merbecoviruses use DPP4 as their host receptor^25^. Unlike ACE2, the ectodomain of DPP4 forms a stable homodimer^36^. Although point mutations have been identified to disrupt dimerization^37^ (**Figure S8a**), they decreased the yield of recombinant protein expression (**Figure S8b**). We therefore generated (DPP4)_n_ with even-number valencies (*n*=2,4,6×, **Figure 5a**) for recombinant expression and purification (**Figure S8c,d**). (DPP4)_n_ showed distinct Mw distributions on mass photometry (**Figure 5b, Figure S8e**) and oligomeric structures under nsEM (**Figure 5c**). Similar to (ACE2)_n_, fusion with coiled-coil motifs did not alter the thermal melting profile or T_m_ of DPP4 (**Figure 5d, Figure S8f**).

**Figure 5.**
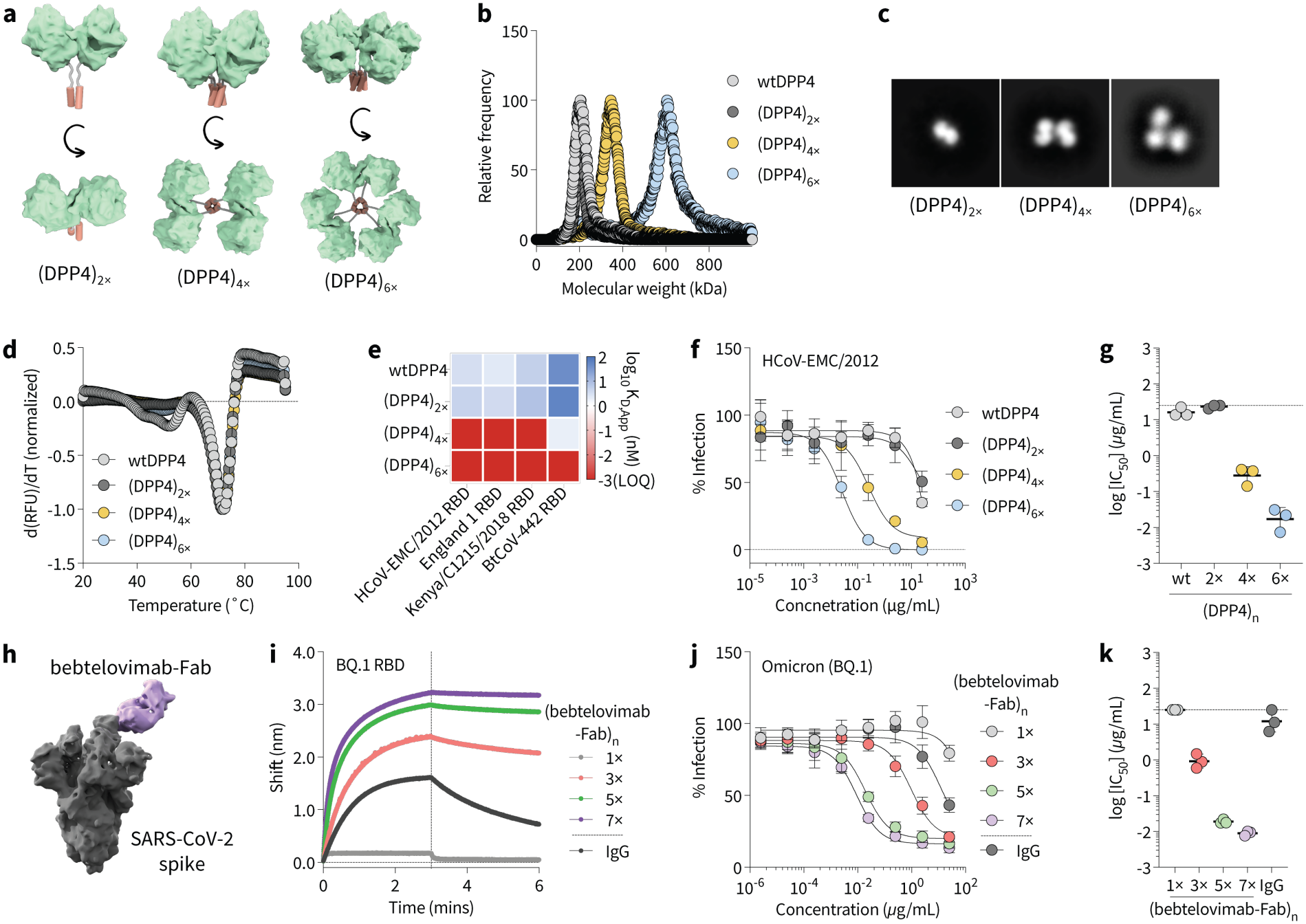
Multivalent design enhances neutralizing activity of DPP4 and bebtelovimab. **a**, Schematic illustration of multivalent DPP4 or (DPP4)_n_ (*n*=2,4,6×). **b**, Mw distribution of (DPP4)_n_ measured by mass photometry. **c**, Representative 2D class averages of (DPP4)_n_ generated from nsEM imaging. **d**, Thermal melting profiles of (DPP4)_n_ measured by differential scanning fluorimetry. **e**, Heatmap of the apparent affinity (K_D,App_) of (DPP4)_n_ for RBDs from different merbecoviruses. K_D,App_ was calculated based on individual binding curves in **Figure S9a-d** and presented as the geometric mean of log_10_-transformed values from two independent measurements. LOQ indicates the limit of quantification (10^-3^ nM). **f**, Neutralization and **g**, IC_50_ against MERS-CoV (HCoV-EMC/2012) pseudovirus by (DPP4)_n_. IC_50_ was calculated based on neutralization curves in (**f**) and presented as the geometric mean ± s.d. of log_10_-transformed values from three independent measurements. **h**, Schematic illustration of spike binding by bebtelovimab. **I**, BLI binding of (bebtelovimab-Fab)_n_ (*n*=1,3,5,7×) and bebtelovimab-IgG to Omicron BQ.1 RBD. The vertical dashed line indicates the beginning of dissociation. **j**, Neutralization and **k**, IC_50_ against Omicron BQ.1 pseudovirus by (bebtelovimab-Fab)_n_ and bebtelovimab-IgG. IC_50_ was calculated based on neutralization curves in (**j**) and presented as the geometric mean of log_10_-transformed values from three independent measurements. Horizontal dashed lines indicate the limit of quantification (25 µg mL^-1^) in **g,h**.

We next measured binding affinity of (DPP4)_n_ for RBD from different merbecoviruses (**Figure S9a-d**). Compared with wild-type DPP4 or (DPP4)_2×_, increased valency in (DPP4)_4×_ and (DPP4)_6×_ enhanced their apparent affinity with faster association rates and reduced dissociation for RBD binding (**Figure 5e**). Binding to MERS-CoV spike protein (HCoV-EMC/2012) also resembled that of RBD (**Figure S9e**), and (DPP4)_n_ showed negligible non-specific binding to RBD from a non-DPP4-tropic virus (SARS-CoV, **Figure S9f**). When tested against pseudotyped merbecoviruses (**Figure 5f, Figure S9g,h**), we observed more than 50- and 800-fold improvement in viral neutralization with (DPP4)_4×_ and (DPP4)_6×_, respectively, relative to wild-type DPP4 or (DPP4)_2×_ (**Figure 5g**, **Figure S9i**). These results extend the multivalent approach to another host receptor for a different subgenus of beta-CoVs.

### Generalizability of the multivalent design to monoclonal antibodies

Beyond host receptors, we investigated whether our approach enhanced neutralizing activity of therapeutic mAbs. We selected bebtelovimab as a test case, which was previously authorized to treat SARS-CoV-2 infection but lost potency against Omicron subvariant BQ.1 and later variants^3^ (**Figure 5h**). To compare with the bivalent bebtelovimab-IgG, we generated multivalent variants using its antigen-binding fragment, referred to as (bebtelovimab-Fab)_n_ (*n*=1,3,5,7×). These proteins were recombinantly expressed and purified (**Figure S10a**) with distinct Mw distributions (**Figure S10b,c**) and almost identical thermal stability profiles (**Figure S10d,e**). While bebtelovimab-Fab showed negligible binding to BQ.1 RBD, increased valency restored high-affinity binding (**Figure 5i**) and potentiated neutralization of the BQ.1 pseudovirus (**Figure 5j**). Compared with bebtelovimab-IgG, the IC_50_ was improved by more than 700- and 1,500-fold with (bebtelovimab-Fab)_5×_ and (bebtelovimab-Fab)_7×_, respectively (**Figure 5k**). Similar to (ACE2)_n_, high-valency bebtelovimab-Fab (*n*=5,7×) extensively crosslinked spike-ferritin nanoparticles into aggregates (**Figure S10f**). The multivalent approach was also compatible with other engineering strategies, such as protein evolution with a structure-informed inverse-folding (IF) model^38^. Incorporating IF-guided mutations into (bebtelovimab-Fab)_n_ further enhanced RBD binding and neutralization of the BQ.1 subvariant **(Figure S10g,h)**. Although high-valency (bebtelovimab-Fab)_n_ (*n*=5,7×) retained RBD binding to later variants (*e.g.*, EG.5.1, BA.2.86, and JN.1, **Figure S10i-k**), their binding was weaker than that of ACE2-RBD interaction and unlikely to provide neutralizing activity. Nonetheless, the multivalent approach effectively restored neutralization potency of bebtelovimab compromised by early escape mutations.

## Discussion

Considering the difficulty of predicting genetic sequences of emerging variants^39^, developing broad-spectrum antiviral therapeutics that resist viral evolution remains a central challenge for pandemic preparedness and response. Engineered receptor decoys are an alternative therapeutic modality to mAbs, and they provide unparalleled breadth across viral variants that share the same host receptor by recapitulating the host-virus interaction, although their potency can be limited by insufficient binding affinity for viral spike proteins^11,12^. In the case of CoVs, while previous efforts have generated affinity- or avidity-enhanced ACE2 variants with improved potency^13–20,22,23^, the contribution and mechanism of multivalency and its geometry to binding affinity and viral neutralization remain incompletely defined. In addition, it is unknown whether engineered ACE2 decoys translate *in vitro* neutralization into *in vivo* protection against high-risk pathogens, such as pre-emergent, pandemic-potential CoVs. Establishing a modular and generalizable platform and demonstrating its protective efficacy will strengthen pandemic preparedness and response to emerging viral threats.

In this study, we designed a series of multivalent ACE2 or (ACE2)_n_ (*n*=1-7×) with distinct oligomeric structures and evaluated their binding affinity, neutralizing activity, and crosslinking of spike proteins. Compared with (ACE2)_1×_, increased valency in (ACE2)_2-7×_ enhanced their RBD binding through faster association and negligible dissociation. Although the kinetic binding constants remain unchanged for individual ACE2, initial RBD binding increases the effective local concentration and facilitates subsequent multivalent interactions, while rapid local rebinding substantially decreases the dissociation rate and prevents complete detachment of the bound (ACE2)_n_. Additionally, previous studies on synthetic antibodies against human immunodeficiency virus-1 (HIV-1) found that maximal neutralization potency requires linkers that span the distance between two Fab binding sites on an HIV-1 envelope trimer^40^. In our (ACE2)_n_ design, adjacent ACE2 units were separated by approximately 110 Å, closely matching the distance between intra-spike RBDs (approximately 100 Å apart) and thus promoting multivalent binding.

While binding affinity is considered a principal driver of neutralization, we show that neutralization potency progressively increased from (ACE2)_1×_ to (ACE2)_7×_ even after apparent affinity plateaued beyond (ACE2)_3×_. Since the coiled-coil motifs contributed less than 10% to the total Mw of (ACE2)_n_, the number of ACE2 units remained comparable at any given mass concentration in our neutralization assays, while increased valency enhanced neutralizing activity beyond improvement from apparent affinity. nsEM analysis revealed that high-valency ACE2 (*n*=5-7×) induced extensive inter-spike crosslinking with formation of micron-sized aggregates that likely sequestered spike proteins and restricted their access to ACE2 receptors on host cells^41^, thereby providing an additional mechanism for enhanced neutralization. We also acknowledge that spike-ferritin nanoparticles served as a surrogate for SARS-CoV-2 virions in the crosslinking experiment, and they differ in dimensions, geometry, and spike density. Additionally, the “HexaPro” spike used in spike-ferritin nanoparticles presents one or two RBDs in the receptor-accessible “up” conformation^42^, while native spike proteins predominantly have one RBD in the “up” state that allows ACE2 binding^43^. These structural differences warrant further investigations of inter-spike crosslinking with authentic virions and whether (ACE2)_n_ triggers the pre- to post-fusion transition of spike proteins^44^.

Compared with (ACE2)_1-5×_, (ACE2)_6×_ and (ACE2)_7×_ consistently and potently neutralized all ACE2-tropic viruses tested, including several zoonotic CoVs that have pandemic potential, WIV1-CoV^34^, SHC014-CoV^45^, RaTG13-CoV^26^, and BtHKU5-CoV-2^27^. Considering the short circulation half-lives of (ACE2)_6×_ and (ACE2)_7×_ when intraperitoneally administered, we envision that they are well-suited for local drug administration to the respiratory tract. We show that intranasal administration of (ACE2)_7×_ significantly reduced viral replication of SARS-CoV-2 LP.8.1 or WIV1-CoV in lung and nasal turbinate tissues. Prophylactic treatment with (ACE2)_7×_ also protected K18-hACE2 mice against lethal challenge with WIV1-CoV, in contrast to previous studies that focused on *in vitro* neutralization with ACE2-based designs^16,21,23,46^. In addition, several mAbs, isolated from SARS-CoV- or SARS-CoV-2-infected patients (*e.g.*, 227.14^47^ or DH1047^48^), have been shown to cross-neutralize WIV1-CoV and confer *in vivo* protection. Nonetheless, 227.14 is susceptible to K390Q/E mutations within SARS-CoV RBD^49^ and lacks neutralizing activity against SHC014-CoV^45^, another zoonotic sarbecovirus with pandemic potential. Similarly, DH1047 effectively neutralized early SARS-CoV-2 VOCs^48^ but lost potency against Omicron subvariants^50^. In contrast to these mAbs, (ACE2)_7×_ inherently resists antigenic variation and viral evolution and maintains its breadth and potency across ACE2-tropic CoVs by design.

Besides ACE2, we generated multivalent DPP4 with enhanced neutralization of different merbecoviruses, which represent another subgenus of beta-CoVs with pandemic potential^35^. Compared with wild-type DPP4 or (DPP4)_2×_, (DPP4)_4×_ and (DPP4)_6×_ substantially boosted viral neutralization to subnanomolar and picomolar potency, respectively. In addition to enhanced potency, DPP4-based decoys have been shown to inhibit emergence of escape mutants in serial viral passage, whereas viral escape quickly emerged and resisted neutralization by mAbs^51^. Although not demonstrated, enhanced breadth and potency of (DPP4)_6×_ suggest that it may protect against lethal challenge with merbecoviruses. Since our multivalent approach is preprogrammed by fusion with coiled-coil motifs in a single genetic construct, these high-valency therapeutics are compatible with mRNA and lipid nanoparticle-based drug delivery strategies for pandemic preparedness and rapid response.

Our results also have implications for antibody engineering. The antiparallel (ACE2)_4×_ shares tetrameric valency with dimeric IgA, which exhibits superior neutralization potency compared to IgG, presumably through increased apparent affinity or crosslinking of spike proteins on viral surfaces^52^. Compared with antiparallel (ACE2)_4×_, the unidirectional display of (ACE2)_4×_ further enhanced apparent affinity, inter-spike crosslinking, and neutralization potency, suggesting that increasing the effective local concentration of binding motifs in close proximity may further boost their neutralizing activity. While IgM has even higher valency than IgA and IgG, its relatively planar structure promotes inter-particle crosslinking but sterically restricts spike binding to adjacent Fabs^53^. As shown with (ACE2)_5-7×_, high valency alone was sufficient to drive inter-spike crosslinking and achieve picomolar potency, providing an alternative framework for designing high-avidity or multispecific antibodies^30,54^. Additionally, we showed that increasing valency restored the picomolar potency of bebtelovimab against its BQ.1 escape variant. The V445P mutation that emerged in later variants altered the backbone conformational dynamics of RBD^55^, significantly reduced interaction with bebtelovimab paratopes, and conferred resistance to neutralization by multivalent bebtelovimab, highlighting the limitation of the avidity-based approach. Nonetheless, combining multi-epitope targeting with multivalency may further mitigate susceptibility of mAbs to viral escape^30,54^.

In summary, we designed a series of multivalent ACE2 using coiled-coil motifs, evaluated their binding affinity and neutralization potency, determined the crosslinking mechanism underlying enhanced neutralization, and demonstrated protective efficacy against both the SARS-CoV-2 LP.8.1 variant and pre-emergent WIV1-CoV. We anticipate that our approach can be extended to design broad-spectrum and ultrapotent antiviral therapeutics for pandemic preparedness and response against other antigenically diverse or emerging pathogens, such as HIV-1, influenza virus, and Lassa virus.

## Methods

### Cell lines

HEK-293T cells were purchased from the American Type Culture Collection (ATCC) and maintained in D10 medium – Dulbecco’s Modified Eagle Medium (DMEM, Corning) supplemented with 10% fetal bovine serum (GeminiBio), 10 mM HEPES (Cytiva), and 1% penicillin/streptomycin/L-glutamine (Gibco). HeLa-ACE2/TMPRSS2 and HeLa-DPP4 cells were generously provided by Dr. Peter S. Kim at Stanford University School of Medicine and were maintained in D10 medium. Vero E6 TMPRSS2-T2A-ACE2 cells for virus titrations were generously provided by Dr. Barney Graham at the Vaccine Research Center, NIAID, and were maintained in high-glucose DMEM supplemented with 10% fetal bovine serum and antibiotic/antimycotic solution along with puromycin (1 µg mL^-1^). Vero E6 TMPRSS2 cells (JCRB Cell Bank) for focus reduction neutralization test (FRNT) assays were maintained similar to the other Vero E6 cell line but with G418 (1 mg mL^-1^). Expi293F cells were purchased from Thermo Fisher and maintained in FreeStyle293/Expi293 medium (2:1, *v/v*, Thermo Fisher) in polycarbonate shaking flasks (Triforest Labware). Stellar competent cells were purchased from Takara Bio.

### Cloning

DNA encoding human ACE2 (residues 19-615) with an inactivating mutation (H345L) followed by the coiled-coil motifs was cloned into a mammalian expression vector (pADD2) by In-Fusion (Takara Bio). DNA encoding human DPP4 (residues 39-766) with an inactivating mutation (Y547F) followed by the coiled-coil motifs was cloned into pADD2 by In-Fusion. Sequences of coiled-coil motifs were based on the following PDB IDs: 2ZTA, 1GCM, 1GCL, 4PND, 4PN9, 4PNA, 7Q1S, and 2B1F. (ACE2)_2×_ and (DPP4)_2×_ included an N-terminal 6×His tag, whereas all other multivalent constructs contained C-terminal 6×His tags. DNA encoding RBD from different CoVs was cloned into the pADD2 vector with an Avi-Tag and a 6×His tag on the C-terminus. DNA encoding spike from different CoVs was cloned into the pADD2 vector with a GCN4 trimerization domain followed by an Avi-Tag and a 6×His tag on the C-terminus. DNA encoding the variable heavy chain (HC) or the variable light chain (LC) of bebtelovimab was inserted into an expression plasmid encoding the VRC01 CH1 constant domain followed by the coiled-coil motifs or the VRC01 LC constant domain, respectively. All plasmid sequences were confirmed by Sanger sequencing (Functional Biosciences) or whole-plasmid sequencing (Plasmidsaurus). For transfection, plasmids were transformed into Stellar cells, isolated by Maxiprep kits (NucleoBond Xtra Maxi kit, Macherey-Nagel), filtered through a sterile 0.45-µm membrane in a biosafety cabinet, and stored at −20 °C.

### Protein expression and purification

All proteins were recombinantly expressed in Expi293F cells. Briefly, Expi293F cells were cultured at 37 °C under constant shaking (130 rpm) in a humidified CO2 (8%) incubator. Expi293F cells were transfected at a density of 3-4 × 10^6^ cells per mL. For 200 mL transfection, the transfection mixture was prepared by adding 160 µg plasmid DNA (from Maxiprep) to 20 mL expression medium, followed by the dropwise addition of 260 µL FectoPro transfection reagent (Polyplus) with vigorous mixing. For IgG or Fab production in 200 mL Expi293F cells, the transfection mixture contained 100 µg HC plasmid DNA and 100 µg LC plasmid DNA. Transfection mixtures were incubated at room temperature for 10 min before being transferred to Expi293F cells. D-glucose (4 g L^-1^, Sigma-Aldrich) was added to the cells immediately post-transfection to increase recombinant protein production. Cells were harvested on day four or five by centrifugation at 7000 ×*g* for 5 min. The supernatant was filtered through a 0.45-µm membrane for subsequent purification processes. Biotinylated proteins were expressed using the same protocol but in the presence of the BirA enzyme.

Proteins with 6×His tags were purified with HisPur Ni-NTA resin (Thermo Fisher). Filtered supernatant from Expi293F cells was mixed with Ni-NTA resin (10 mL resin per liter supernatant) and incubated at 4 °C overnight. The mixture was then passed through a gravity-flow column (Marvelgent Biosciences), washed with 20 mM imidazole in HEPES buffer saline (HBS, 20 mM HEPES, pH 7.4, 150 mM NaCl), and then eluted with 300 mM imidazole in HBS. Elution was concentrated with centrifugal filters (50 or 100 kDa MWCO, Millipore Sigma) for size-exclusion chromatography using a Superose 6 (Increase 10/300 GL, Cytiva) or Superdex 200 column (Increase 10/300 GL, Cytiva) on an ÄKTA Protein Purification System (Cytiva). Peak fractions were pooled, concentrated, buffer-exchanged to HBS with 10% glycerol, and filtered through a 0.22-µm membrane.

Bebtelovimab-IgG and ACE2-IgG-Fc were purified with MabSelect SuRe protein A chromatography. Filtered supernatant from Expi293F cells was directly applied to a MabSelect PrismA column (Cytiva) on an ÄKTA system. The column was washed with HBS, and then antibodies were eluted with glycine (100 mM, pH 2.8) into HEPES buffer (1 M, pH 8.0). Fractions were concentrated and buffer-exchanged to HBS with 10% glycerol.

Protein concentration was determined by absorbance at 280 nm (A_280_), and the purity was assessed by protein gel electrophoresis. Protein samples were flash-frozen in liquid nitrogen and stored at −80 °C.

### Size-exclusion chromatography coupled with multi-angle light scattering (SEC-MALS) analysis

SEC-MALS analysis of (ACE2)_n_ was performed on a 1260 Infinity II high-performance liquid chromatography system (Agilent) coupled with miniDAWN and Optilab detectors (Wyatt Technologies) for light scattering and refractive index analysis. Purified protein samples (0.2 to 0.5 mg mL^-1^) were loaded onto a Superdex 200 column (Increase 3.2/300, Cytiva) sequentially for analysis. ASTRA software (version 7.3.2.21, Wyatt Technologies) was used for quantitative data analysis.

### Differential scanning fluorimetry

Thermal melting profiles of proteins were measured by differential scanning fluorimetry on a CFX Connect Real-Time PCR Detection System (Bio-Rad). Protein samples (0.1 mg mL^-1^) were mixed with SYPRO Protein Gel Stains (5×, Thermo Fisher) and transferred to a 96-well qPCR plate (USA Scientific). Samples were then subjected to a temperature gradient from 20 to 95 °C at a heating rate of 1 °C per 10 seconds. Thermal melting curves were plotted using the normalized first derivative of the relative fluorescence unit (RFU). Melting temperatures represented peaks in the thermal melting curves.

### Mass photometry

Measurements were performed on a Refeyn TwoMP instrument equipped with AcquireMP and DiscoverMP software (Refeyn Ltd). Briefly, microscope cover slides were rinsed with isopropanol and Milli-Q water, then dried under nitrogen gas. Sample chambers were assembled using silicon cassettes (Millipore Sigma), and the instrument lens was coated with immersion oil before placing slides on the sample stage. HBS (15 µL) was added to the sample chamber, and then the instrument was focused prior to data acquisition. Protein samples (1 to 3 µL, 200 nM in HBS) were added to HBS in the sample chamber and thoroughly mixed before analysis. Measurements were repeated using freshly prepared samples with technical triplicates in separate wells. Data were analyzed using Refeyn DiscoverMP, in which interferometric contrast values were converted to apparent molecular masses using an established calibration curve. Processed single-particle mass detection events were exported and plotted.

### Negative-stain electron microscopy

(ACE2)_n_ or (DPP4)_n_ proteins (11.1 or 3.7 µg mL^-1^, 4 µL) were pipetted onto a glow-discharged, carbon-coated copper grid (Electron Microscopy Sciences) for 1 minute. Grids were then washed with 20 µL HBS twice, 20 µL uranyl acetate (2%, *w/v*) twice, and then stained with 20 µL uranyl acetate for one minute before air drying. Images were acquired at 73,000× magnification (1.99 Å per pixel) on a Talos L120C transmission electron microscope (Thermo Fisher Scientific) operating at 120 kV, equipped with a Ceta-M camera. Electron micrographs were collected in a semi-automated fashion before data processing in cryoSPARC (v4.7.1), including particle picking and selection and 2D reconstruction.

Complexes of (ACE2)_n_ and spike-ferritin nanoparticles (final concentration, 122 nM) were prepared by incubating the two at a 1:1 (*n/n*) ACE2:RBD ratio for 5 or 30 min at room temperature. The concentration of (ACE2)_n_-spike-ferritin complexes was adjusted to the equivalent of 10 nM spike-ferritin, and then samples were pipetted onto glow-discharged, carbon-coated copper grids followed by staining with uranyl formate (2%, *w/v*). Images were acquired at various magnifications on a Talos F200C microscope (Thermo Fisher Scientific) operating at 200 kV, equipped with a BM-Ceta camera. Electron micrographs were processed with ImageJ (version 1.54p).

### Biolayer interferometry (BLI)

BLI experiments were performed on an OctetRed 96 system (FortéBio). All samples were diluted with the Octet buffer (PBS with 0.02% Tween-20 and 0.1% BSA), and assays were performed under agitation (1000 rpm). C-terminal biotinylated RBD and spike proteins (400-800 nM) were loaded onto Streptavidin biosensors (Sartorius) and then dipped into sample solutions (100 nM for ACE2, DPP4, and bebtelovimab-Fab samples) for binding analysis followed by dissociation in the Octet buffer. Data were processed by Data Analysis software (version 9.0.0.15, FortéBio) for calculation of apparent binding affinity (K_D,App_) and then plotted.

### Pseudotyped lentiviruses and neutralization assays

Spike-pseudotyped lentiviruses encoding a luciferase-ZsGreen reporter were produced in Expi293F cells by co-transfection of five plasmids^56^. This five-plasmid system includes a packaging vector (pHAGE-Luc2-IRES-ZsGreen), a plasmid encoding CoV spike proteins (*e.g.*, pHDM-SARS-CoV-2-spikeΔ21), and three helper plasmids (pHDM-Hgpm2, pHDM-Tat1b, and pRC-CMV_Rev1b). Expi293F cells were adjusted to 3 × 10^6^ cells per mL one day before transfection. For 20 mL Expi293F cells, the transfection mixture was prepared by adding five plasmids (20 µg packaging vector, 6.8 µg plasmid encoding spike protein, and 4.4 µg of each helper plasmid) to 2 mL FreeStyle293/Expi293 medium, followed by the dropwise addition of 60 µL BioT transfection reagent (Bioland Scientific) with vigorous mixing. After 10-min incubation at room temperature, the transfection mixture was transferred to Expi293F cells. Expi293F cells were immediately boosted with D-glucose (4 g L^-1^). Twenty-four hours post-transfection, cells were pelleted and resuspended in 20 mL fresh FreeStyle293/Expi293 medium and boosted with D-glucose (4 g L^-1^) and valproic acid (3 mM). Seventy-two hours post-transfection, viruses were harvested and filtered through a 0.45-µm membrane. SHC014-CoV and RaTG13-CoV pseudoviruses were prepared using chimeric spike constructs, namely SHC014-CoV or RaTG13-CoV RBD plus the remainder of SARS-CoV spikeΔ21^28^. Pseudotyped lentiviruses with low infectivity (*e.g.*, BtHKU5-CoV-2) were concentrated with the Lenti-X concentrator (Takara) and resuspended in D10 medium. Pseudotyped lentiviruses were aliquoted, flash-frozen in liquid nitrogen, stored at −80 °C, and titrated before further use.

### Neutralization assays against pseudoviruses

Neutralization of ACE2-tropic pseudoviruses was performed with HeLa-ACE2/TMPRSS2 cells. Cells were seeded in white-walled, white-bottom 96-well plates (Falcon) at a density of 10,000 cells per well one day before the assay (day 0). On day 1, ACE2 proteins or bebtelovimab variants (0.1 mg mL^-1^) were filtered through a sterile 0.22-µm membrane (Spin-X, Corning) and then diluted with an equal volume of D10 medium to 0.05 mg mL^-1^ as the starting concentration for dilution series. Subsequently, samples were serially diluted in D10 medium and mixed with pseudoviruses (diluted in D10 medium, supplemented with polybrene, 1:1000, *v/v*) for 1 hour before being transferred to HeLa-ACE2/TMPRSS2 cells. On day 3, medium was removed, and 70 µL of luciferase substrate (BriteLite Plus, Perkin Elmer) was added to each well. Luminescent signals were recorded on a microplate reader (Tecan M200). Similarly, neutralization of pseudotyped merbecoviruses was performed with HeLa-DPP4 cells. HeLa-DPP4 cells were seeded at a density of 10,000 cells per well one day before the assay (day 0). On day 1, DPP4 proteins (0.1 mg mL^-1^) were filtered through a sterile 0.22-µm membrane and then diluted with an equal volume of D10 medium to 0.05 mg mL^-1^ as the starting concentration for dilution series. Subsequently, samples were serially diluted in D10 medium and mixed with pseudoviruses for 1 hour before being transferred to HeLa-DPP4 cells. On day 4, medium was removed, and 70 µL of luciferase substrate was added to each well. Luminescent signals were recorded on a microplate reader. Percent infection was normalized to cells only (0% infection) and virus only (100% infection) on each plate.

### Viral fusion assay

The split nano-luciferase was used for the kinetic measurement of host-virus fusion. The LgBiT subunit was fused to the C-terminus of human ACE2 (19-815) with a glycine-serine linker, and the resulting plasmid was used to transiently transfect Expi293F cells. The HiBiT subunit was fused to the C-terminus of SARS-CoV-2 spike protein (pHDM-SARS-CoV-2-spikeΔ21 with D614G mutation), and the resulting plasmid was used to generate lentiviruses. ACE2 proteins (0.1 mg mL^-1^) were filtered through a sterile 0.22-µm membrane and then diluted with an equal volume of D10 medium to 0.05 mg mL^-1^ as the starting concentration for dilution series. Subsequently, samples were serially diluted in D10 medium and mixed with SARS-CoV-2 D614G-HiBiT pseudoviruses for one hour in a white-walled, clear-bottom 96-well plate. Transiently transfected Expi293F cells (three days post-transfection) were pelleted and resuspended in fresh medium and then added to the (ACE2)_n_-pseudovirus mixture (40,000 cells per well). The nano-luciferase substrate, endurazine (1:1000 dilution, *v/v*, Promega), was then added to each well. The plate was transferred to a microplate reader for kinetic measurements for 6 hours.

### Cell viability assay

HEK-293T cells were seeded in white-walled, clear-bottom 96-well plates (Thermo Fisher Scientific) at a density of 10,000 cells per well one day before the assay (day 0). (ACE2)_n_ samples (25 µg mL^-1^) were added to HEK-293T cells and incubated for 48 hours. Cell viability was measured with the CellTiter Blue assay. Resazurin (10 µL, 1 mg mL^-1^) was added to each well and incubated for 1 hour before recording fluorescence intensity (excitation 560 nm, emission 590 nm) on a microplate reader.

### Biosafety and containment for coronaviruses

Research with authentic SARS-CoV-2 D614G, LP.8.1, and WIV1-CoV was performed under biosafety level 3 agriculture (BSL-3Ag) containment at the Influenza Research Institute of the University of Wisconsin with a protocol approved by the University of Wisconsin-Madison’s Institutional Biosafety Committee. Animal studies were performed under a protocol (#V006426) approved by the Institutional Animal Care and Use Committee at the University of Wisconsin-Madison. The BSL-3Ag laboratory is designed to meet and exceed the standards outlined in Biosafety in Microbiological and Biomedical Laboratories (6^th^ edition).

### Focus Reduction Neutralization Test (FRNT) assay for coronaviruses

Serial dilutions of (ACE2)_n_ were mixed with 1,000 focus-forming units of virus per well and incubated at 37 °C for 1 hour. The mixture was then added to Vero E6 TMPRSS2 cells and incubated for 1 hour at 37 °C before being covered with methylcellulose. Plates were incubated for 16 hours before formalin fixation. Foci were stained with mouse anti-SARS-CoV nucleoprotein (clone 1C7C7, Sigma-Aldrich, #MA5-29982, 1:10,000) followed by goat anti-mouse IgG secondary antibody, HRP-conjugated (Thermo Fisher, #31430, 1:2000). TruBlue substrate (SeraCare Life Sciences) was then added, and foci counts were determined using an ImmunoSpot S6 Analyzer with ImmunoCapture and BioSpot software (Cellular Technology).

### Pharmacokinetics study in mice

All animals were maintained in accordance with the Public Health Service Policy (PHS) for Humane Care and Use of Laboratory Animals under a protocol (#A006864) approved by the Institutional Animal Care and Use Committee at the University of Wisconsin-Madison. Pharmacokinetics of (ACE2)_6×_ and (ACE2)_7×_ were evaluated by intraperitoneal administration (1 mg kg^-1^ of mouse body weight) into C57BL/6 mice (5 weeks, male). Serum samples were collected through the tail vein at 0.5, 3, 6, 12, 24, and 48 hours post-injection for concentration determination. To measure the amount of (ACE2)_6×_ and (ACE2)_7×_, we coated Nunc 96-well MaxiSorp plates with rabbit anti-ACE2 antibody (Abcam EPR24705-45, 2 µg mL^-1^ in PBS, 50 µL per well) for 1 hour at room temperature. Plates were washed 3 times with Milli-Q water (300 µL) using a plate washer and then blocked with ChonBlock (100 µL per well) overnight at 4 °C. For subsequent steps, all dilutions were made in PBS with 0.02% Tween 20 and 0.1% BSA, and ELISA plates were rinsed with PBST between steps. Serum samples with proper dilutions were added to the plate and detected with the mouse anti-His tag antibody (1:4,000). Goat anti-mouse IgG, HRP-conjugated (1:4,000), was then added for 1-hour incubation before rinsing with PBST 6 times. ELISA plates were developed with the 3,3’,5,5’-tetramethylbenzidine (TMB) substrate for 6 min and terminated with sulfuric acid (2 M). Absorbance at 450 nm was recorded on a microplate reader. (ACE2)_6×_ and (ACE2)_7×_ with a series of known concentrations (starting from 600 ng mL^-1^ followed by 3-fold dilutions) were used to establish standard curves, and the amount of serum (ACE2)_6×_ and (ACE2)_7×_ was quantified by fitting the absorbance values to standard curves.

### Challenge studies

Female K18-hACE2 transgenic mice (6-8 weeks) were purchased from The Jackson Laboratory, maintained with 12-hour light/dark cycles at 65-75 °F with 40-60% humidity in the BSL-3Ag facility, and randomly grouped for the studies. Under isoflurane anesthesia, mice were treated with PBS or (ACE2)_7×_ (100 µg per mouse) *via* intranasal administration (30 µL in total, with 15 µL into each nostril). Twenty-four hours before or after drug administration, mice were infected with the SARS-CoV-2 LP.8.1 variant or WIV1-CoV at 10^5^ pfu, an established inoculation dose that results in clinical disease (30 µL in total, with 15 µL into each nostril). Three days after infection, mice were euthanized to extract lung and nasal turbinate tissues to assess viral replication. Tissues were homogenized, clarified, and then applied to confluent Vero E6 TMPRSS2-T2A-ACE2 cell monolayers to determine viral titers. To evaluate protective efficacy, mice were treated with PBS or (ACE2)_7×_ *via* intranasal administration and then infected with WIV1-CoV (10^5^ pfu) 24 hours later *via* intranasal inoculation. Mice were monitored daily for signs of illness, and body weights were recorded for 10 days. Mice were euthanized if they lost 25% or more of their initial body weight or could not remain upright.

## Statistics and reproducibility

All *in vitro* experiments were repeated at least twice with similar results. Statistics were analyzed using GraphPad Prism software (version 10.6.1). Non-transformed data are presented as mean ± s.d. K_D,App_ and IC_50_ values were log_10_-transformed and presented as geometric mean ± s.d. Comparisons of two groups were performed using the two-tailed Mann–Whitney U-test. Comparisons of more than two groups were performed using one-way ANOVA followed by a Bonferroni test. *P* values of 0.05 or less are considered significant.

## Data availability

All data supporting the results of this study are available within the main text and its supplementary information.

## Acknowledgements

We thank members of the Xu and Halfmann laboratories for fruitful discussions on the project. We thank Z. Cao, A. Yang, and C. Schiff for technical assistance with the study. We thank the Cryo-Electron Microscopy Research Center, 3D Cell Electron Microscopy Core Facility, Biophysics Instrumentation Facility, and the Influenza Research Institute at the University of Wisconsin-Madison for technical support.

## Funding

This work was supported by startup funds from the Department of Biochemistry at University of Wisconsin-Madison and USDA Hatch Formula Grant (#7009886) to D.X., and by the University of Wisconsin’s Office of the Vice Chancellor for Research (OVCR) to P.J.H. N.A.M. was supported by the Molecular Biophysics Training Program (MBTP) at the University of Wisconsin-Madison (T32GM158463).

## Author contributions

Conceptualization: D.X. Methodology: Y.P., T.W., S.L., P.J.H., D.X. Investigation: Y.P., T.W., S.L., N.A.M., J.C., P.J.H., D.X. Supervision: P.J.H., D.X. Writing – original draft, review & editing: Y.P., T.W., S.L., N.A.M., J.C., P.J.H., D.X.

## Competing interests

All authors declare no competing interests.

## Notes

### Competing Interest Statement

The authors have declared no competing interest.

