## Supplementary material for "Designing broad and ultrapotent antiviral therapeutics *via* multivalency": SI

### Supplementary Figures and Legends

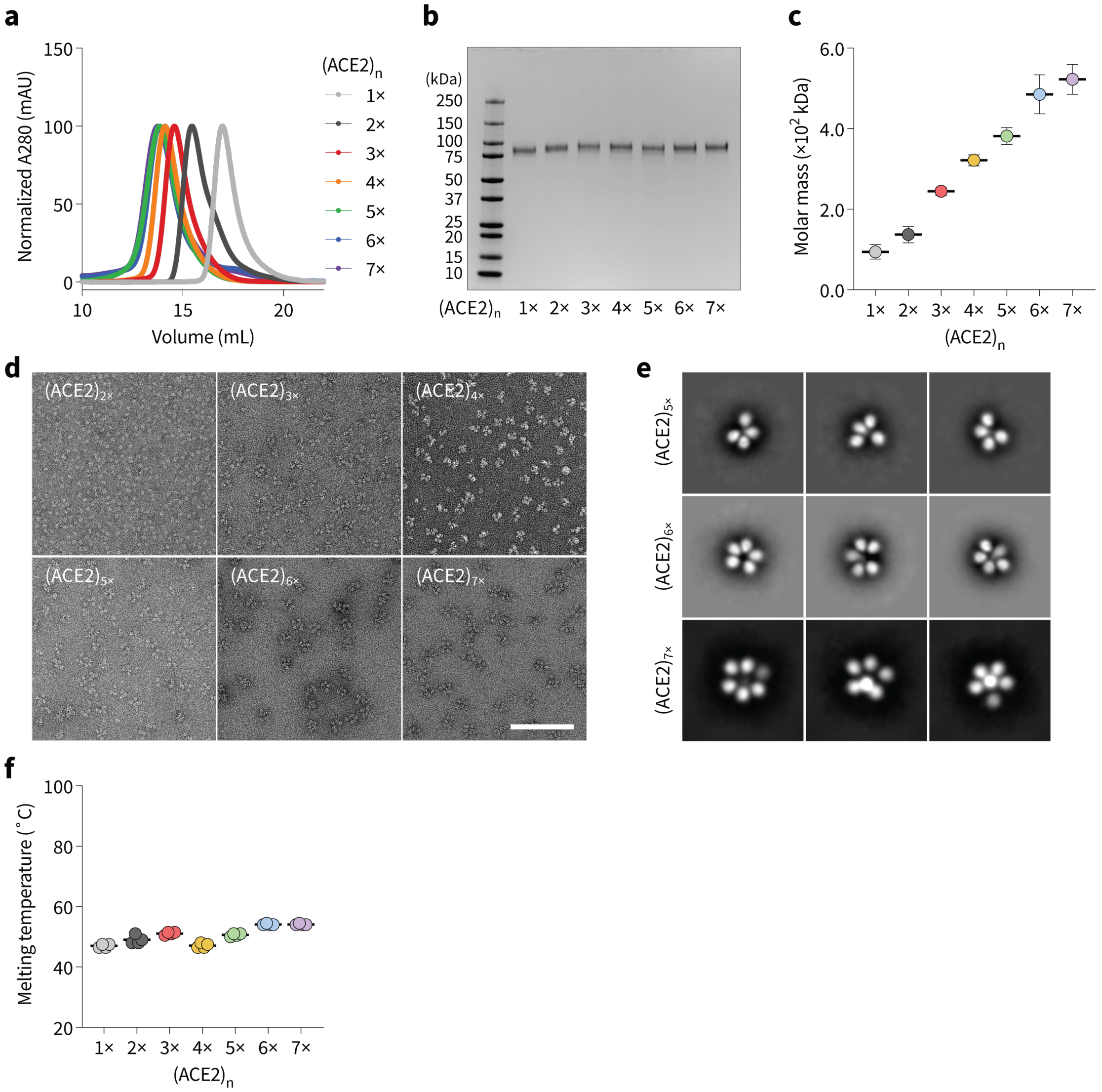


**Supplementary Fig. 1. Biochemical and structural characterization of $(ACE2)_n$. a**, Size-exclusion chromatograph and **b**, gel electrophoresis of $(ACE2)_n$ proteins. $(ACE2)_n$ was purified on a Superose 6 column, and gel was stained with Coomassie brilliant blue. **c**, Mw or molar mass of $(ACE2)_n$ calculated from the size-exclusion chromatography coupled with multi-angle light scattering analysis. Data are presented as mean Mw ± (% s.d.). **d**, Representative nsEM images of $(ACE2)_n$. Scale bar, 100 nm. **e**, Representative 2D class averages of high-valency $(ACE2)_n$ ($n$=5-7×) with one fewer than expected ACE2 units. **f**, Thermal melting temperature ($T_m$) of $(ACE2)_n$ measured by differential scanning fluorimetry. Data are presented as mean ± s.d. ($n$=4 samples per group).

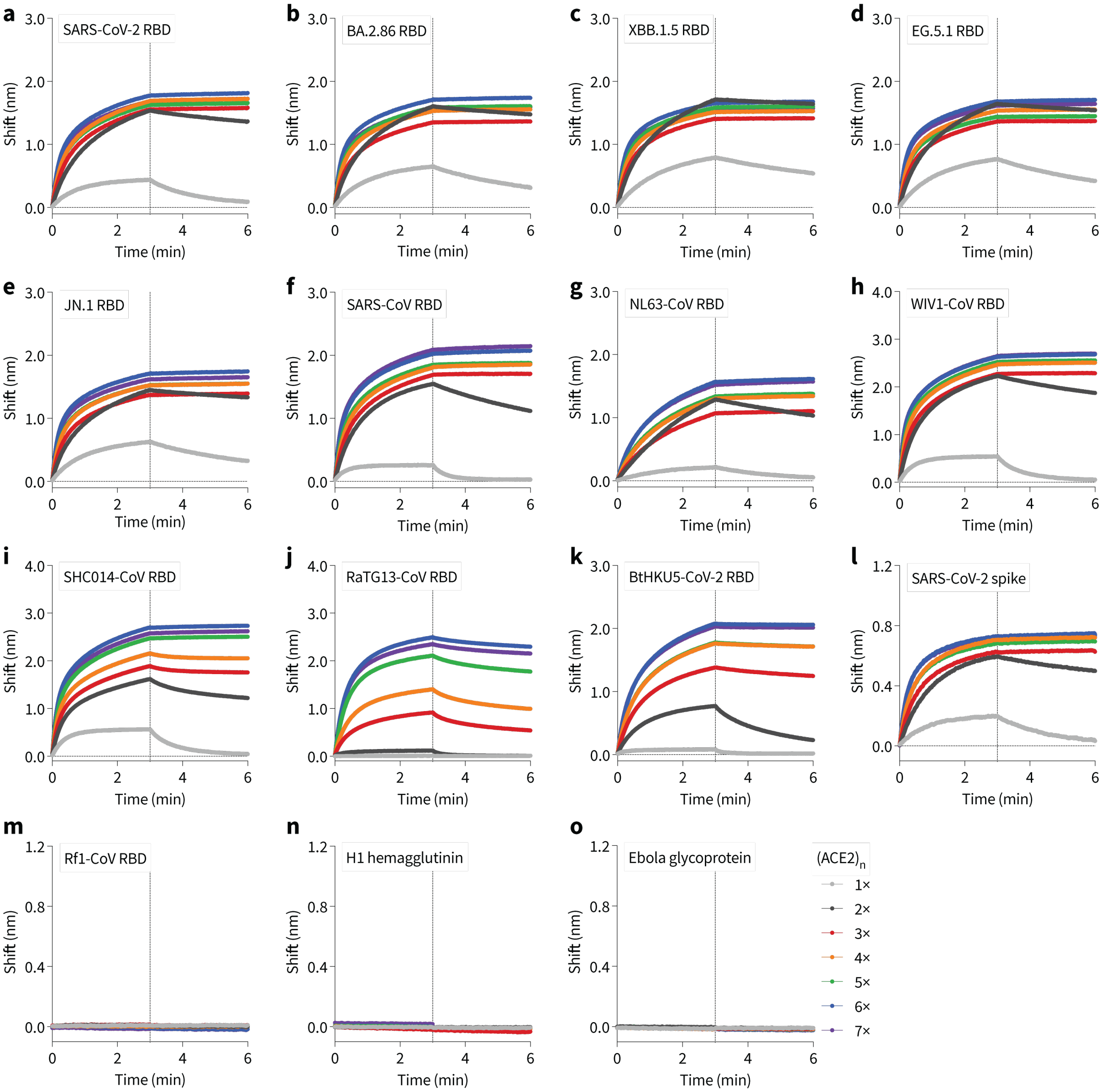



**Supplementary Fig. 2. Characterization of $(ACE2)_n$ binding with BLI. a-k**, Binding of $(ACE2)_n$ to RBDs from (**a**) SARS-CoV-2, (**b**) BA.2.86, (**c**) XBB.1.5, (**d**) EG.5.1, (**e**) JN.1, (**f**) SARS-CoV, (**g**) NL63-CoV, (**h**) WIV1-CoV, (**i**) SHC014-CoV, (**j**) RaTG13-CoV, or (**k**) BtHKU5-CoV-2. **l**, Binding of $(ACE2)_n$ to SARS-CoV-2 spike. **m-o**, Binding of $(ACE2)_n$ to (**m**) Rf1-CoV RBD, (**n**) H1 hemagglutinin, or (**o**) Ebola glycoprotein.

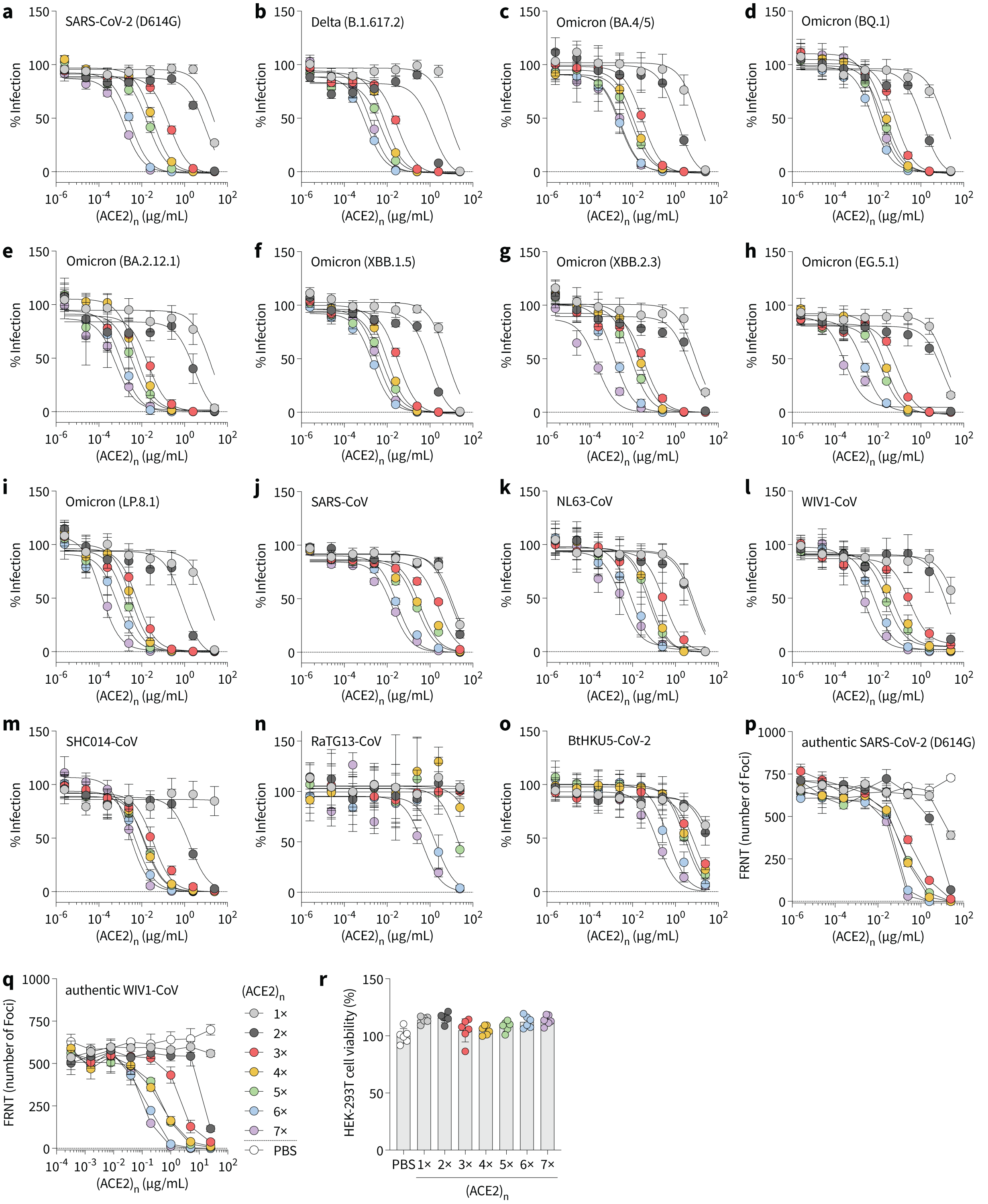


**Supplementary Fig. 3. Characterization of viral neutralization and biocompatibility of $(ACE2)_n$. a-o**, Neutralization of pseudotyped ACE2-tropic CoVs by $(ACE2)_n$, including (**a**) SARS-CoV-2 (D614G), (**b**) Delta (B.1.617.2), (**c**) Omicron (BA.4/5), (**d**) Omicron (BQ.1), (**e**) Omicron (BA.2.12.1), (**f**) Omicron (XBB.1.5), (**g**) Omicron (XBB.2.3), (**h**) Omicron (EG.5.1), (**i**) Omicron (LP.8.1), (**j**) SARS-CoV, (**k**)

NL63-CoV, (**l**) WIV-CoV, (**m**) SHC014-CoV, (**n**) RaTG13-CoV, and (**n**) BtHKU5-CoV-2. Data are presented as mean ± s.d. ($n$=3 individual measurements with technical triplicates). **p,q**, Neutralization of authentic (**p**) SARS-CoV-2 (D614G) or (**q**) WIV1-CoV by $(ACE2)_n$ with the focus reduction neutralization test (FRNT). Data are presented as mean ± s.d. ($n$=3 technical replicates). **r**, Viability of HEK-293T cells after 48-hour incubation with $(ACE2)_n$ (25 µg $mL^{-1}$). PBS-treated cells served as the control. Data are presented as mean ± s.d. ($n$=6 samples per group).

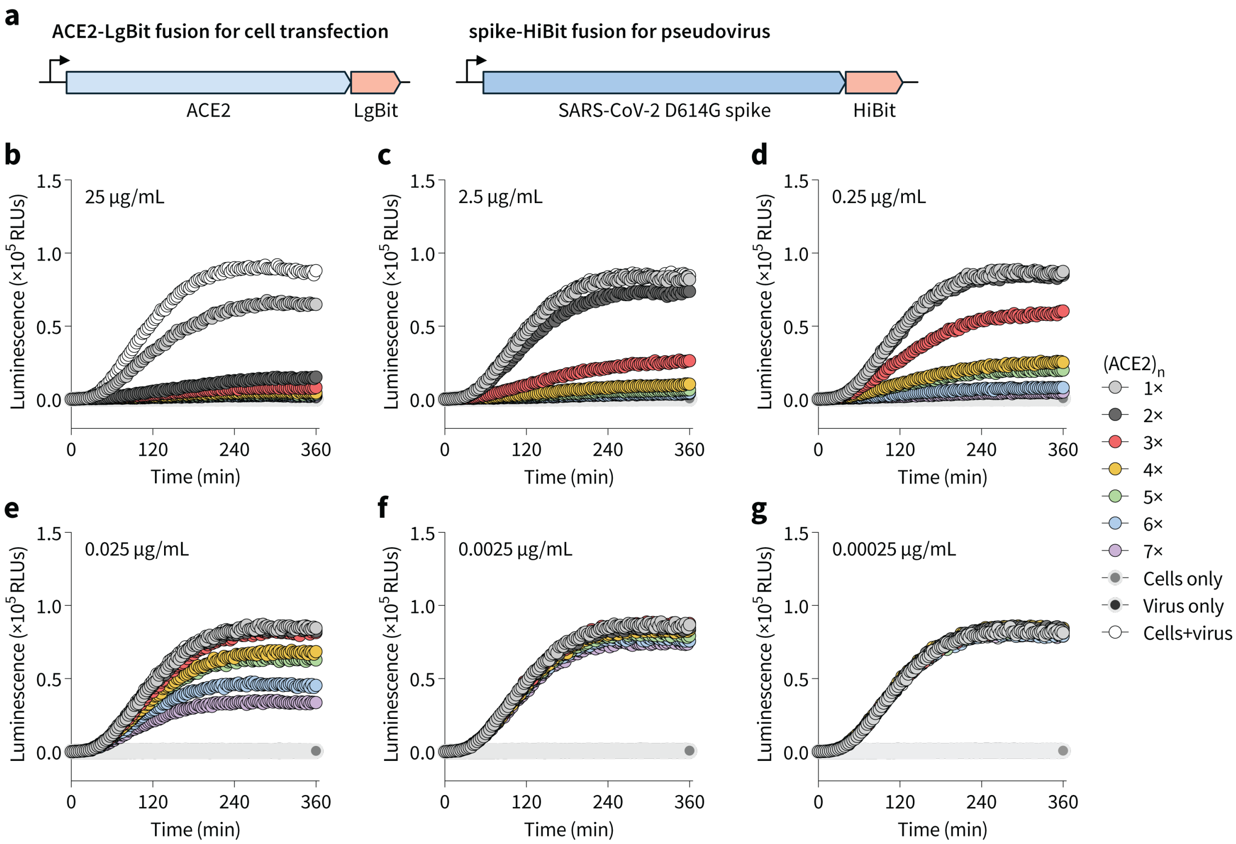


**Supplementary Fig. 4. Characterization of virus-host fusion inhibition by $(ACE2)_n$. a**, Genetic constructs used in the fusion assay. LgBiT and HiBiT subunits were fused to the C-terminus of ACE2 and SARS-CoV-2 (D614G variant) spike, respectively. **b-g**, Virus-host fusion kinetics between SARS-CoV-2 (D614G variant) and ACE2-expressing cells in the presence of $(ACE2)_n$ at different concentrations (**b**, 25 µg $mL^{-1}$; **c**, 2.5 µg $mL^{-1}$; **d**, 0.25 µg $mL^{-1}$; **e**, 0.025 µg $mL^{-1}$; **f**, 0.0025 µg $mL^{-1}$; **g**, 0.00025 µg $mL^{-1}$). Complementation of LgBiT and HiBiT subunits reconstitutes the functional nano-luciferase, and its luminescence was recorded for 6 hours.

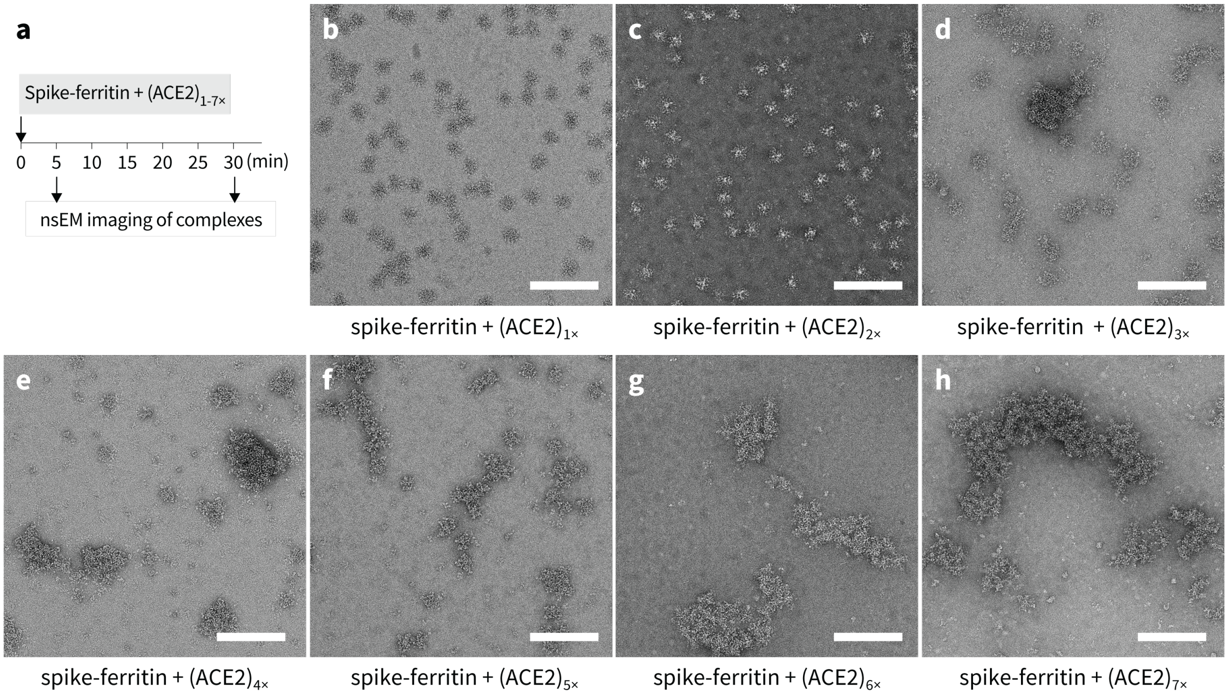



**Supplementary Fig. 5. Characterization of inter-spike crosslinking by $(ACE2)_n$. a**, Experimental setup to evaluate crosslinking of spike-ferritin nanoparticles by $(ACE2)_n$ after 5 or 30 min incubation. **b-h**, Representative nsEM images of complex formation between $(ACE2)_n$ and spike-ferritin nanoparticles after 5 min incubation. Scale bar, 200 nm in **b-h**.

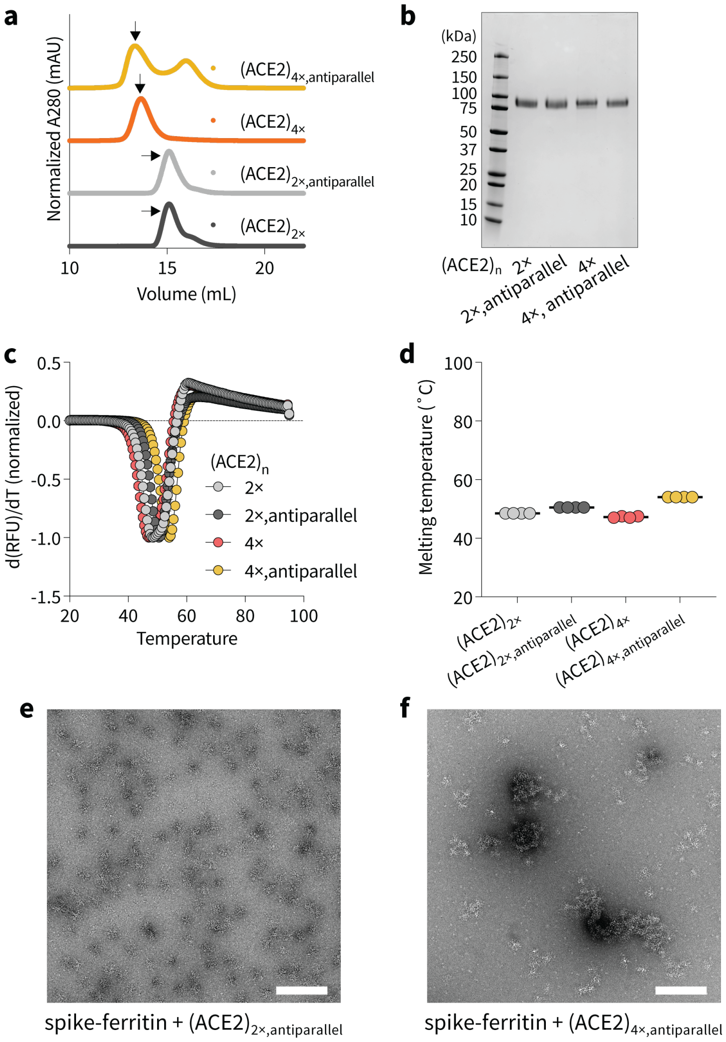


**Supplementary Fig. 6. Characterization of antiparallel $(ACE2)_{2×}$ and $(ACE2)_{4×}$.** **a**, Size-exclusion chromatograph and **b**, gel electrophoresis of $(ACE2)_n$ proteins. $(ACE2)_n$ was purified on a Superose 6 column, and gel was stained with Coomassie brilliant blue. **c**, Thermal melting profiles and **d**, $T_m$ of $(ACE2)_n$ measured by differential scanning fluorimetry. Data are presented as mean ± s.d. in **d** ($n$=4 samples per group). **e,f**, Representative nsEM images of complex formation between (**e**) antiparallel $(ACE2)_{2×}$ or (**f**) antiparallel $(ACE2)_{4×}$ and spike-ferritin after 30 min incubation, respectively. Scale bar, 200 nm in **e,f**.

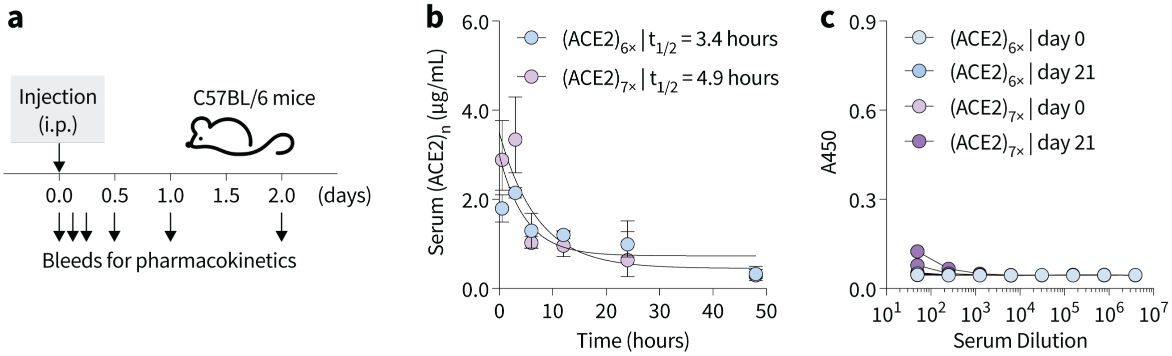


**Supplementary Fig. 7. Pharmacokinetics and immunogenicity of $(ACE2)_{6×}$ and $(ACE2)_{7×}$. a**, Study design to evaluate the pharmacokinetics of $(ACE2)_{6×}$ and $(ACE2)_{7×}$ following intraperitoneal injections in C57BL/6 mice ($n$=3 mice per group). **b**, Serum concentrations of $(ACE2)_n$ at different time points (0.5, 3, 6, 12, 24, and 48 hours) post-injection. Data are presented as mean ± s.d., and half-lives ($t_{1/2}$) were calculated using a one-phase decay model. **c**, Serum reactivity to $(ACE2)_{6×}$ and $(ACE2)_{7×}$ 21 days post-injection. ACE2-IgG-Fc was used to capture anti-ACE2 antibodies from serially diluted mouse sera, followed by detection with goat anti-mouse IgG, HRP-conjugated. Pre-injection sera (day 0) served as the control, and each curve is derived from a single mouse.

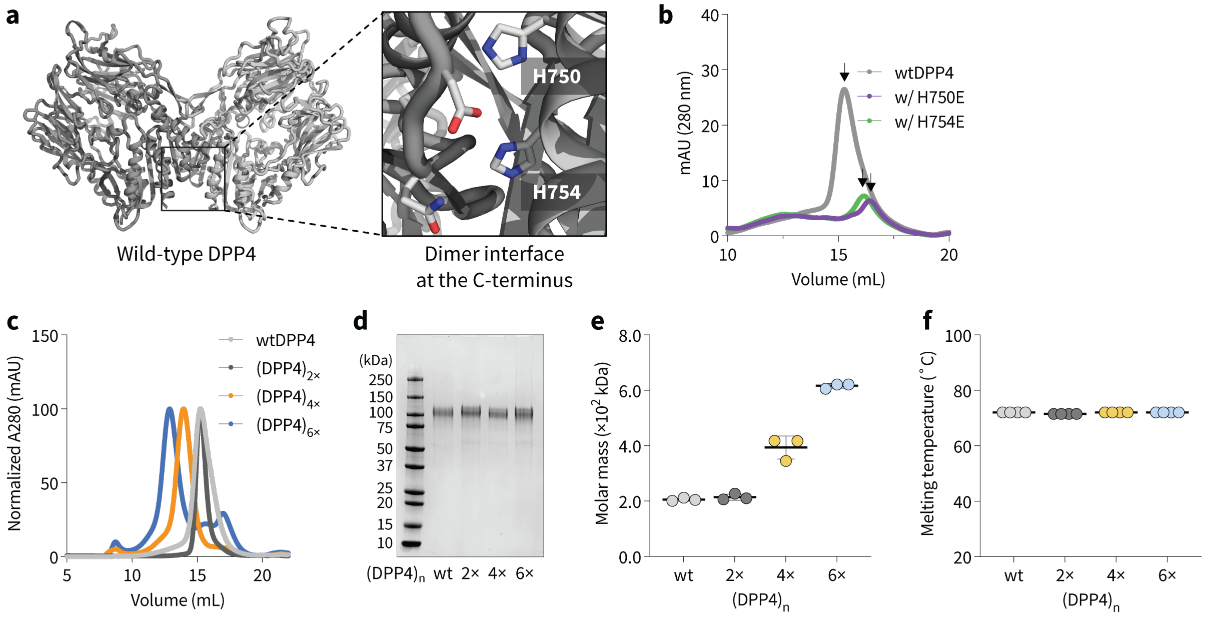



**Supplementary Fig. 8. Biochemical characterization of $(DPP4)_n$. a**, Structural illustration of the wild-type DPP4 homodimer (PDB ID: 1N1M) and two histidine residues (H750 and H754) at the dimer interface. **b**, Recombinant expression and purification of monomeric DPP4 variants with H750E or H754E mutations in comparison with wild-type (wt) DPP4. Arrows indicate peak fractions. **c**, Size-exclusion chromatograph and **d**, gel electrophoresis of $(DPP4)_n$ proteins. $(DPP4)_n$ was purified on a Superose 6 column, and gel was stained with Coomassie brilliant blue. **e**, Mw or molar mass of $(DPP4)_n$ calculated from the mass photometry analysis. Data are presented as mean ± s.d. ($n=3$ samples per group). **f**, $T_m$ of $(DPP4)_n$ measured by differential scanning fluorimetry. Data are presented as mean ± s.d. ($n=4$ samples per group).

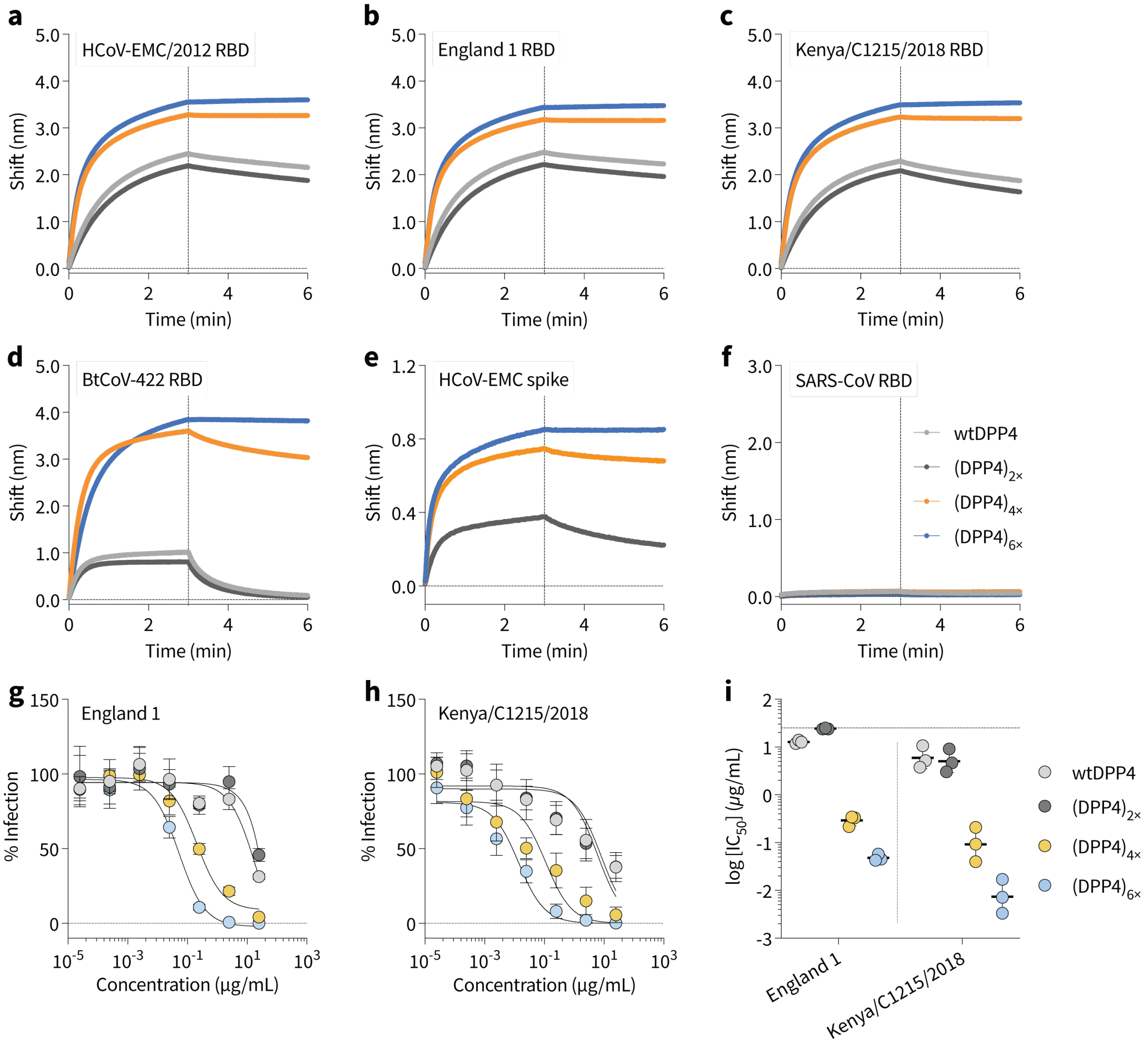



**Supplementary Fig. 9. Characterization of binding and viral neutralization of $(DPP4)_n$. a-d**, Binding of $(DPP4)_n$ to RBDs from (**a**) MERS-CoV (HCoV-EMC/2012), (**b**) MERS-CoV (England 1), (**c**) MERS-CoV (Kenya/C1215/2018), or (**d**) BtCoV-422 RBD. **e**, Binding of $(DPP4)_n$ to MERS-CoV (HCoV-EMC/2012) spike. **f**, Binding of $(DPP4)_n$ to SARS-CoV RBD. Vertical dashed lines indicate the beginning of dissociation in **a-f**. **g,h**, Neutralization of pseudotyped merbecoviruses by $(DPP4)_n$, including (**g**) MERS-CoV (England 1) and (**h**) MERS-CoV (Kenya/C1215/2018). Data are presented as mean ± s.d. ($n$=3 individual measurements with technical triplicates). **i**, $IC_{50}$ against pseudotyped merbecoviruses by $(DPP4)_n$. $IC_{50}$ was calculated based on neutralization curves in (**g,h**) and presented as the geometric mean of $\log_{10}$-transformed values from three independent measurements. The horizontal dashed lines indicate the limit of quantification (25 µg $mL^{-1}$) in **i**.

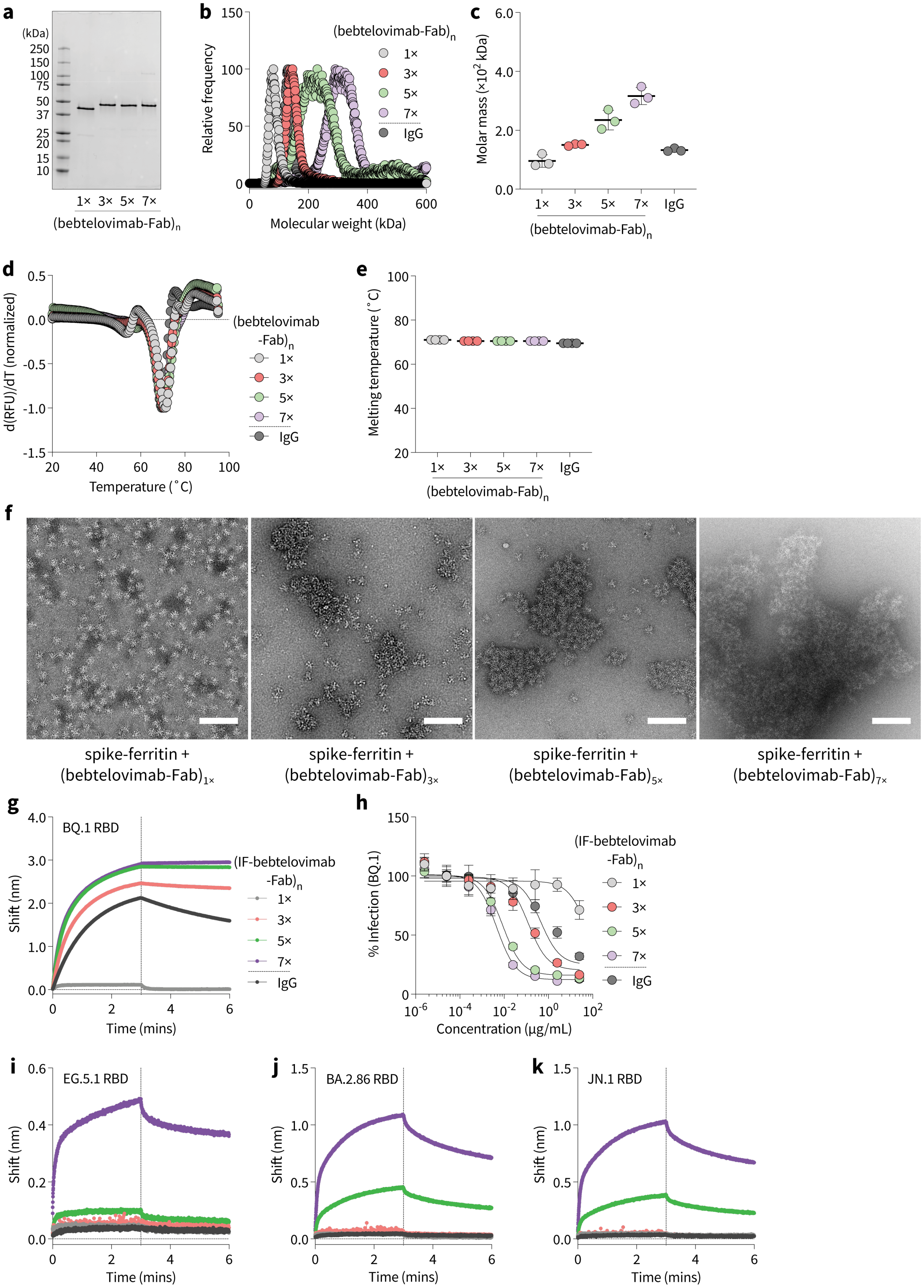

a
(kDa)
250
150
100
75
50
37
25
20
15
10
1× 3× 5× 7×
(bebtelovimab-Fab)$_n$
b
Relative frequency
150
100
50
0
0 200 400 600
Molecular weight (kDa)
(bebtelovimab-Fab)$_n$
1×
3×
5×
7×
IgG
c
Molar mass (×$10^2$ kDa)
6.0
4.0
2.0
0.0
1× 3× 5× 7× IgG
(bebtelovimab-Fab)$_n$
d
d(RFU)/dT (normalized)
0.5
0.0
-0.5
-1.0
-1.5
20 40 60 80 100
Temperature (˚C)
(bebtelovimab
-Fab)$_n$
1×
3×
5×
7×
IgG
e
Melting temperature (˚C)
100
80
60
40
20
1× 3× 5× 7× IgG
(bebtelovimab-Fab)$_n$
f
spike-ferritin +
(bebtelovimab-Fab)$_{1×}$
spike-ferritin +
(bebtelovimab-Fab)$_{3×}$
spike-ferritin +
(bebtelovimab-Fab)$_{5×}$
spike-ferritin +
(bebtelovimab-Fab)$_{7×}$
g
BQ.1 RBD
Shift (nm)
4.0
3.0
2.0
1.0
0.0
0 2 4 6
Time (mins)
(IF-bebtelovimab
-Fab)$_n$
1×
3×
5×
7×
IgG
h
% Infection (BQ.1)
150
100
50
0
$10^{-6}$ $10^{-4}$ $10^{-2}$ $10^{0}$ $10^{2}$
Concentration (µg/mL)
(IF-bebtelovimab
-Fab)$_n$
1×
3×
5×
7×
IgG
i
EG.5.1 RBD
Shift (nm)
0.6
0.4
0.2
0.0
0 2 4 6
Time (mins)
j
BA.2.86 RBD
Shift (nm)
1.5
1.0
0.5
0.0
0 2 4 6
Time (mins)
k
JN.1 RBD
Shift (nm)
1.5
1.0
0.5
0.0
0 2 4 6
Time (mins)

**Supplementary Fig. 10. Characterization of binding and viral neutralization by (bebtelovimab-Fab)$_n$. a**, Gel electrophoresis of (bebtelovimab-Fab)$_n$ proteins. Gel was stained with Coomassie brilliant blue. **b**, Mw distribution and **c**, molar mass of (bebtelovimab-Fab)$_n$ and bebtelovimab-IgG from mass photometry analysis. Data are presented as mean ± s.d. in **c** ($n$=3 samples per group). **d**, Thermal melting profiles and **e**, $T_m$ of (bebtelovimab-Fab)$_n$ and bebtelovimab-IgG measured by differential scanning fluorimetry. Data are presented as mean ± s.d. ($n$=4 samples per group). **f**, Representative nsEM images of complex formation between (bebtelovimab-Fab)$_n$ and spike-ferritin nanoparticles after 30 min incubation, respectively. Scale bar, 200 nm. **g**, Binding of (IF-bebtelovimab-Fab)$_n$ and IF-bebtelovimab-IgG to Omicron BQ.1 RBD. The vertical dashed line indicates the beginning of dissociation. **h**, Neutralization of Omicron BQ.1 pseudovirus by (IF-bebtelovimab-Fab)$_n$ and IF-bebtelovimab-IgG. Data are presented as mean ± s.d. ($n$=3 individual measurements with technical duplicates). **i-k**, Binding of (bebtelovimab-Fab)$_n$ and bebtelovimab-IgG to RBDs from (**i**) EG.5.1, (**j**) BA.2.86, or (**k**) JN.1 variant.
